# Engineering Modular Photosynthetic Whole-Cell Cascades to Produce High-Value Phenolic Derivatives

**DOI:** 10.64898/2026.12.14.773850

**Authors:** Giovanni Loprete, Lenny Malihan-Yap, Peter Erlsbacher, Asia Picchi, Anna Alberton, Anna Santin, Isabella Migliorati, Giorgio Perin, Tomas Morosinotto, Robert Kourist, Elisabetta Bergantino

## Abstract

Photosynthetic microorganisms offer opportunities for resource-efficient biomanufacturing, yet integrating chemically distinct reactions into multistep processes remains challenging owing to their divergent catalytic and operational requirements. In this work, we developed a modular photosynthetic whole-cell platform coupling oxyfunctionalization, endogenous hydrolysis and glycosylation in engineered cyanobacteria. Using salidroside production from raspberry ketone as a model process, host–enzyme compatibility, cellular physiology, biomass loading, light delivery and reactor design were identified as key determinants to translate individual photosynthetic transformations into an integrated, modular biocatalytic process. The platform exploits photosynthetically generated NADPH, oxygen, and endogenous UDP-glucose metabolism to support oxidative catalysis and glycosylation without external regeneration of the cofactor or supplementation of activated sugar-donor. Moreover, a sixfold reduction in the E-factor was further achieved through the integration of cultivation and biotransformation, without a detectable loss in biomass-specific oxyfunctionalization activity. Performing the catalytic steps sequentially, rather than combining them in a single co-culture, allows their distinct operating requirements to be addressed independently, enabling salidroside production at 2.3 g L^−1^, without intermediate purification. Both modules operate in 500 mL internally illuminated photobioreactors and accommodate alternative substrates without further genetic engineering, demonstrating the versatility of the platform for producing structurally diverse glycosides of pharmacological interest, such as icariside D2 and rosin. These findings highlight process architecture and metabolic integration as complementary strategies to strain engineering for flexible and resource-efficient photosynthetic biomanufacturing.

## INTRODUCTION

The demand for high-value molecules traditionally obtained from natural sources is driving the search for sustainable production methods. Microbial cell factories offer a promising alternative that combines the selectivity of biocatalysis with resource-efficient biological production. Among these molecules, glycosylated natural products are important in pharmaceutical, nutraceutical and fine chemical applications. Glycosylation is a key strategy for expanding the structural and functional diversity of molecules, as the attachment of sugar moieties can modulate physicochemical properties, including solubility and stability, as well as bioavailability, and molecular recognition, thereby influencing biological activity [1–3]. However, access to structurally defined glycosides still relies substantially on plant extraction or chemical synthesis, which often requires multiple protection and deprotection steps to control regioselectivity and stereochemistry [1,2,4]. Plant-derived production is further constrained by variable metabolite accumulation, cultivation requirements and dependence on biological feedstocks, potentially affecting production consistency and supply reliability. To overcome these limitations, enzyme-based (i.e. biocatalytic) production strategies have emerged as promising alternatives, exploiting the intrinsic regio- and stereoselectivity of enzymes to generate structurally defined glycosides.

Biocatalytic glycosylation using uridine diphosphate (UDP)-dependent glycosyltransferases (UGTs) offers a selective alternative under mild conditions, but its application can be limited by the cost and availability of activated sugar donors such as UDP-glucose, and the need for a coupling system for their regeneration [4,5]. These constraints become particularly relevant when glycosylation is coupled to upstream reactions that generate the corresponding aglycone, requiring the coordinated supply of substrates, cofactors and activated sugar donors, thereby enhancing system complexity. Developing sustainable manufacturing routes for glycosylated natural products remains a significant challenge, particularly in integrating aglycone formation and glycosylation while minimizing the use of additional reagents and processing steps [6].

Microbial cell factories can integrate precursor formation, sugar-donor regeneration and glycosyltransferase activity within a single biological system [2,5,7]. Yet, whole-cell cascade performance depends not only on enzyme activity and specificity, but also on heterologous protein abundance, substrate transport, intracellular cofactor supply and competition with native metabolism. Importantly, such microbial platforms developed for glycosylated natural product biosynthesis rely on heterotrophic microorganisms, requiring organic carbon sources and nutrient inputs that contribute to process costs and resources consumption [6].

Salidroside (tyrosol β-D-glucoside), a phenylethanoid glycoside found in *Rhodiola* species and investigated for its biological properties, exemplifies these challenges [7,8]. Metabolic engineering and microbial co-cultivation have achieved gram-per-litre production titres; these approaches may require dedicated strategies to enhance UDP-glucose availability and balance the demands of different reaction modules [7]. Alternative platforms that simplify sugar-donor supply and allow flexible organization of multistep pathways could expand the options for sustainable glycoside production.

Photosynthetic microorganisms have emerged as promising, comparatively underexplored platforms for this purpose. Cyanobacteria and microalgae use light energy to support cellular metabolism, generating reducing equivalents through photosynthetic electron transport and releasing oxygen through water oxidation while consuming atmospheric CO_2_. These capabilities can support redox-intensive transformations, including monooxygenase-catalysed oxyfunctionalization, reducing dependence on externally supplied reducing cofactors and oxygen [9]. Photosynthetic metabolism also supports the biosynthesis of nucleotide sugars, including UDP-glucose, potentially linking oxidative transformations and glycosylation within a single whole-cell platform. Thus, photosynthesis-based processes can significantly reduce the overall costs and energy demands.

Realizing this potential requires more than successful enzyme production. Host-enzyme compatibility, substrate accessibility, cofactor availability, light distribution and biomass concentration influence catalytic performances. Furthermore, the optimal conditions for individual reactions in a cascade may differ, complicating their simultaneous operation and scale-up. Although photosynthesis-driven oxyfunctionalization has been demonstrated in engineered cyanobacteria and implemented in photobioreactors [10,11], its integration with glycosylation and the development of effective process configurations at increased reaction volumes remain important challenges. Here, we establish an alternative route to salidroside production that bypasses conventional aromatic amino acid biosynthesis, using raspberry ketone as the starting substrate in a photosynthetic whole-cell platform based on two engineered *Synechocystis* sp. PCC 6803 strains. By integrating three reactions in a cascade, i.e., monooxygenase-mediated oxyfunctionalization, endogenous ester hydrolysis and glycosyltransferase-catalysed glycosylation (Fig. 1), we investigate enzyme vs. host compatibility, reaction conditions, pathway organization and reactor operation. We demonstrate salidroside production supported by endogenous UDP-glucose biosynthesis from photosynthetically fixed carbon, without supplementation of UDP-glucose or exogenous organic precursors and evaluate the integration of cell cultivation and biotransformation to reduce material consumption and enhance sustainability of the process, while maintaining catalytic performance. We further evaluate co-culture and sequential configurations to determine how the individual catalytic steps can be coordinated and transferred to larger working volumes. Finally, the two engineered strains were tested separately for oxyfunctionalization and glycosylation, respectively, using substrates other than raspberry ketone and tyrosol. Both strains exhibited catalytic activity, highlighting the versatility of the platform and its potential to be further expanded towards the production of a broader range of target compounds.

**Figure 1.**
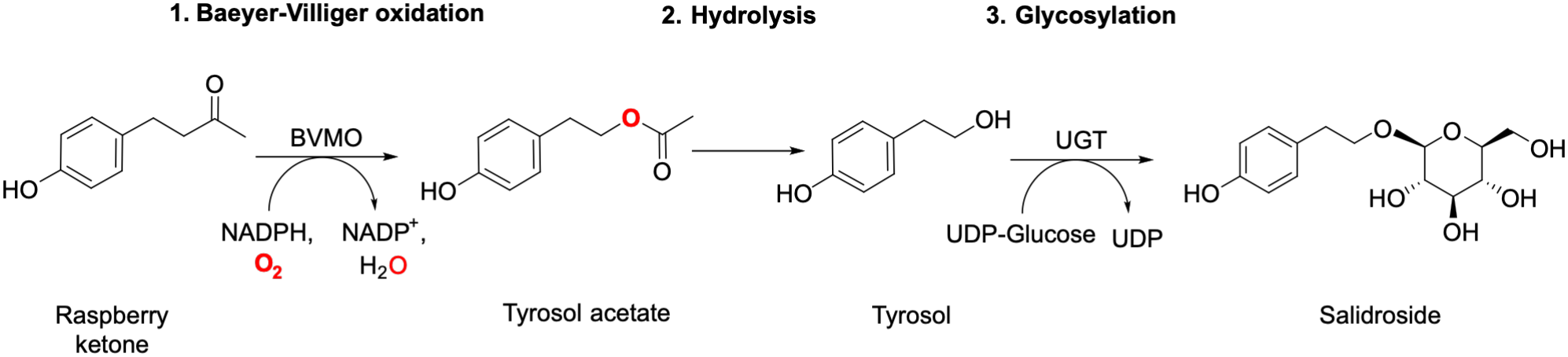
Schematic representation of the enzymatic cascade for the biocatalytic production of salidroside from raspberry ketone.

## RESULTS

### From *in vitro* activity to whole-cell performance: selecting biocatalyst and host

In a previous study, we have identified two Baeyer-Villiger monooxygenases (BVMOs) from photosynthetic organisms with distinct evolutionary origins, i.e. *Cm*BVMO from the extremophilic red alga *Cyanidioschyzon merolae* and *Pp*BVMO from the moss *Physcomitrella patens. Cm*BVMO and the evolved variant *Pp*BVMO_Y160H were selected for their reported activity towards raspberry ketone, the substrate of the first reaction in the proposed biosynthetic pathway (Fig. 1). When purified from *Escherichia coli, Pp*BVMO_Y160H exhibited approximately five-fold higher *in vitro* activity towards raspberry ketone than *Cm*BVMO (50.7 and 11.2 s^-1^ mM respective k_cat_/K_M_) [12].

To assess their performance in a photosynthetic whole-cell context, we engineered *Synechocystis* sp. PCC 6803 (hereafter *Synechocystis*) to produce either enzyme, generating *Syn*_*Cm*BVMO and *Syn*_*Pp*BVMO_Y160H. In small-scale biotransformations, the *in vitro* activity ranking was reversed, i.e., *Syn*_*Cm*BVMO completely consumed raspberry ketone within 24 h, producing up to 0.47 g L^−1^ tyrosol acetate (TyrAc; 2.6 mM), whereas *Syn*_*Pp*BVMO_Y160H achieved only 0.14 g L^−1^ (0.8 mM) TyrAc and 63% substrate conversion (Fig. 2A,B). Tyrosol also accumulated in the medium, reaching 0.28 g L^−1^ (2 mM) after 48 h with *Syn*_*Cm*BVMO. As hydrolysis occurred only in the presence of cyanobacterial cells, rather than in cell-free BG-11 medium, it was attributable to endogenous cellular activity (Fig. 2C). Interestingly, the opposite was observed when enzymes were purified from *E. coli*, demonstrating that *in vitro* activity alone does not predict whole-cell performance, which can instead be governed by the intracellular availability of the functional biocatalyst as was shown in a previous study [13].

**Figure 2.**
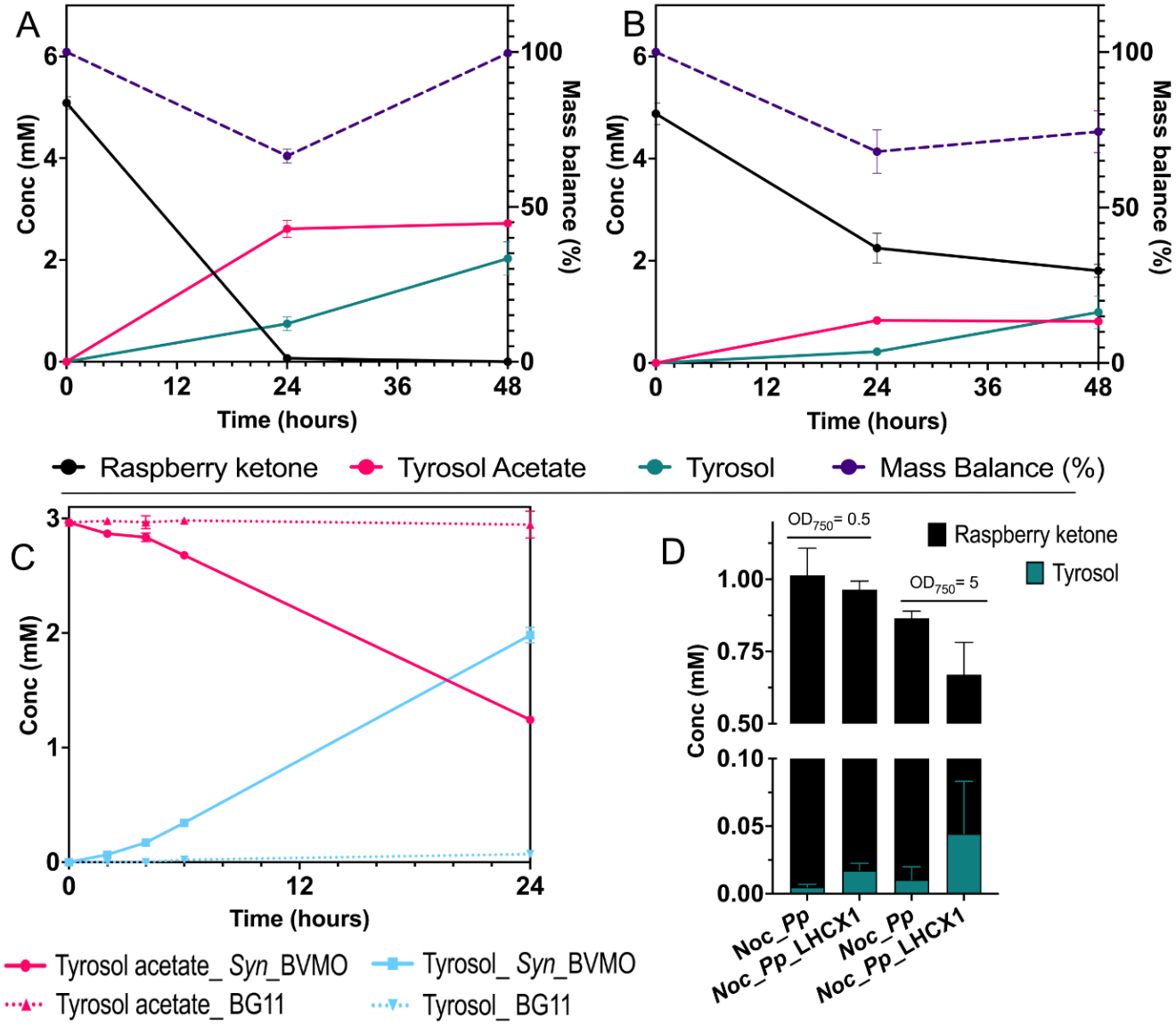
Host-dependent performance of BVMO variants in photosynthetic whole-cell biotransformations of raspberry ketone. Time courses of raspberry ketone conversion by **(A)** *Syn_Cm*BVMO and **(B)** *Syn_Pp*BVMO_Y160H at OD_750_ = 10 and 5 mM substrate. Raspberry ketone, TyrAc and tyrosol concentrations (left axis) and mass balance (right axis) are shown over 48 h. **(C)** Hydrolysis of 3 mM TyrAc to tyrosol in the presence of *Syn_Cm*BVMO cells or in cell-free BG-11 medium over 24 h. **(D)** Tyrosol production from 1 mM raspberry ketone by *N. oceanica* expressing *Pp*BVMO_Y160H, either cytosolically or fused to the LHCX1 targeting sequence. Biotransformations were performed for seven days at an initial OD_750_ of 0.5 or 5 under a 12 h light/12 h dark cycle at 150 µmol photons •m^−2^ •s^−1^. Data are mean ± SD (n = 3 independent replicates)

Western-blot analysis revealed higher detectable accumulation of *Cm*BVMO than *Pp*BVMO_Y160H in the cyanobacterial host (Fig. S1). These differences cannot be explained by codon usage and are thus due to many other possible factors such as protein folding, stability, maturation, cofactor incorporation or intracellular degradation that may favour *Cm*BVMO activity over *Pp*BVMO_Y160H.

To further assess possible hosts for BVMO activity, we next tested the photosynthetic eukaryote *Nannochloropsis oceanica*, a marine microalga emerging as a promising chassis for photosynthetic biomanufacturing [14]. Besides sharing a photoautotrophic lifestyle with *Synechocystis, N. oceanica* possesses a secondary plastid derived from a red algal endosymbiont, providing an evolutionary link to the primary plastid of *C. merolae* [15]. We therefore explored whether this eukaryotic host could support the functional expression of *Cm*BVMO and *Pp*BVMO_Y160H (Fig. S2).

Using the *N. oceanica* TdTomato strain [16], we generated four lines producing either BVMO in the cytosol or fused to cTPLHCX1, a thylakoid-targeting sequence [17], able to direct proteins to thylakoid membranes, which was tested to improve access to photosynthetically regenerated NADPH.

Neither *Cm*BVMO-expressing strain showed detectable substrate conversion while both *Pp*BVMO_Y160H-expressing strains converted raspberry ketone to tyrosol, without detectable TyrAc accumulation, suggesting rapid hydrolysis of the intermediate compound by endogenous microalgal activity (Fig. 2D).

Thylakoid targeting increased tyrosol production approximately four-fold, from 0.005 to 0.02 mM. Increasing the initial biomass concentration to OD_750_ = 5 improved the performance, reaching 0.045 mM extracellular tyrosol after seven days.

These results demonstrate the potential to extend photosynthetic whole-cell biocatalysis approaches to other species, but also revealed host-dependent differences in BVMO performance. Despite successful tyrosol production in the microalga, the substantially higher activity achieved with *Syn*_*Cm*BVMO established this strain (*Syn*_BVMO hereafter) as the preferred candidate for further process development towards photosynthetic salidroside production.

### Substrate loading, biomass density and reactor geometry shape whole-cell biotransformation performance

To optimize the whole-cell cascade, we first assessed the effect of substrate concentration on the two independent reactions at OD_750_ = 5 (Fig. 3A). Raspberry ketone oxyfunctionalization by *Syn*_BVMO was fastest at 1 mM substrate, reaching approximately 0.7 mM h^−1^, with no statistically significant difference up to 5 mM raspberry ketone (*p*=0.54), but decreased at 10 mM. Conversely, TyrAc hydrolysis accelerated with increasing substrate concentration, reaching approximately 0.20 mM h^−1^ at 5 mM. These distinct responses indicate that the two cascade steps are differently affected by substrate availability.

**Figure 3.**
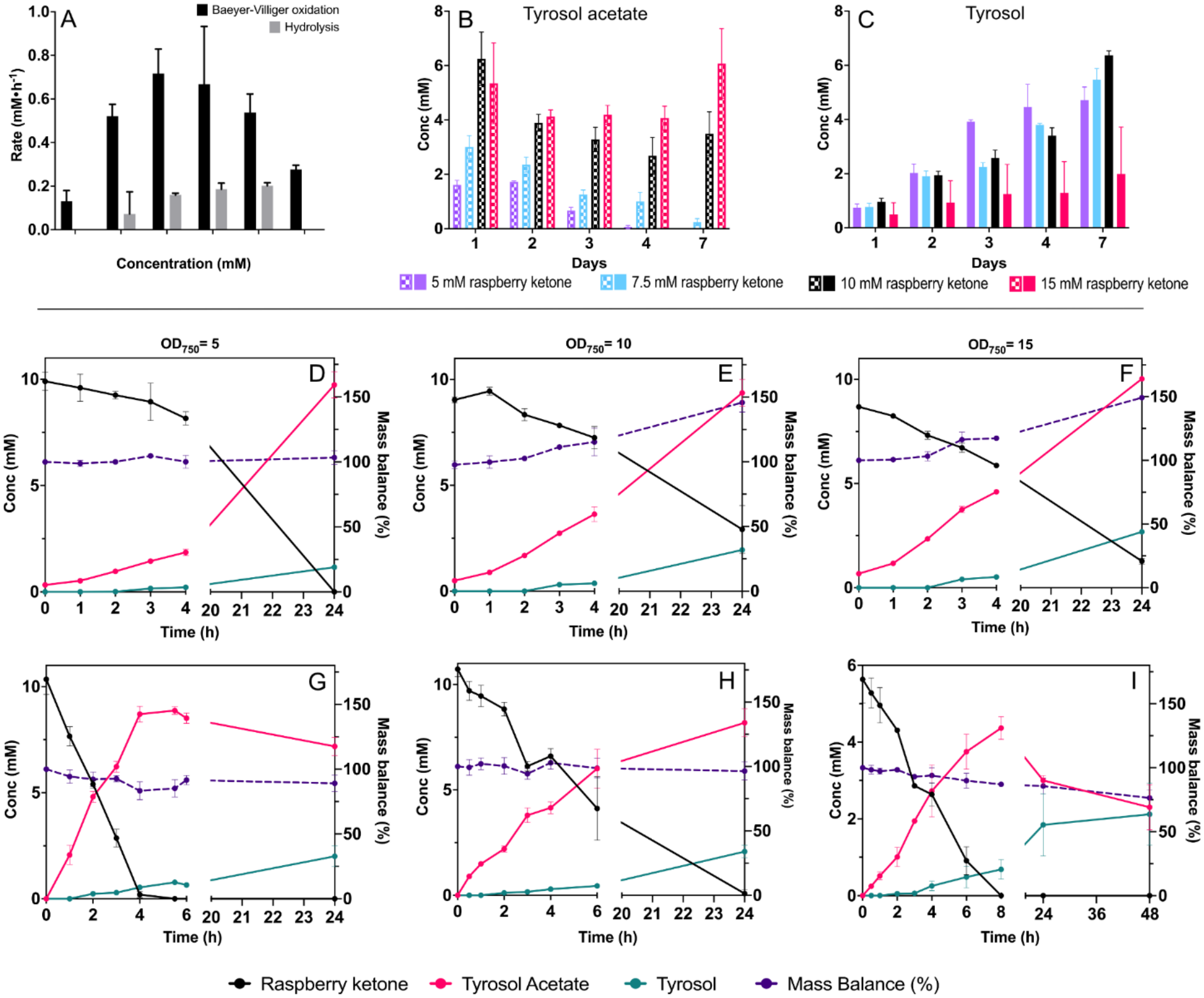
Substrate loading and biomass density determine whole-cell biotransformation performance in the oxidation of raspberry ketone by *Syn*_BVMO. **(A)** Initial rates of TyrAc or tyrosol formation as a function of substrate concentration at OD_750_ = 5, calculated from product concentrations after 1 h. Data are mean ± SD (n = 3 independent replicates). Time courses of TyrAc **(B)** and tyrosol **(C)** accumulation over seven days at initial raspberry ketone concentrations of 5, 7.5, 10 and 15 mM at OD_750_ = 10 in flasks. Biotransformations, performed in 5 mL bubbling reactor, of 10 mM raspberry ketone at OD_750_ = 5 **(D)**, 10 **(E)** and 15 **(F)**, monitored over 24 h. Data are mean ± SD (n = 2 independent replicates) and Time courses of raspberry ketone (10 mM, OD_750_ = 15) conversions in **(G)** vials (1 ml working volume), **(H)** flasks (5 mL working volume) and **(I)** flat panel photobioreactor (5 mM raspberry ketone, OD_750_ = 5 and 120 mL working volume). Data are mean ± SD (n = 3 independent replicates).

We then evaluated maximum product accumulation at initial raspberry ketone concentrations of 5-15 mM (Fig. 3B, C). At 10 mM, TyrAc peaked at 6.2 mM within 24 h, while tyrosol reached 6.4 mM after seven days. Increasing the substrate concentration to 15 mM did not improve the process; instead, a significant reduction in TyrAc accumulation was observed. Hence, 10 mM raspberry ketone was selected as the optimal substrate concentration for subsequent process optimization.

We next investigated biomass concentration at 10 mM substrate (OD_750_ = 5, 10 and 15; Fig. 3D-F). Increasing cell density enhanced volumetric production rates for both TyrAc (0.48, 0.91 and 1.25 mM h^−1^) and tyrosol (0.16, 0.31 and 0.41 mM h^−1^). However, tripling biomass loading increased productivity by only approximately 2.5-fold. Specific activities showed a decreasing trend at higher cellular densities (Table S1), suggesting diminishing returns at high biomass concentrations. Self-shading, which may restrict photosynthetic NADPH regeneration, could contribute to this limitation.

The light-dependent oxyfunctionalization was influenced by reactor geometry, with 1 mL vials achieving nearly twice the initial TyrAc production rate of flasks under identical incident light intensity, despite comparable tyrosol concentrations after 48 h (Fig. 3G, H and Table S2).

To assess process transferability to larger working volumes, biotransformations were performed in a flat-panel photobioreactor at OD_750_ = 5 and 5 mM raspberry ketone. Under these conditions, TyrAc reached 4.37 mM within 8 h (87% conversion), while tyrosol accumulated to 2.66 mM after 48 h (Fig. 3I and Table S3).

Photosynthetically evolved O_2_ sustained oxyfunctionalization without external oxygen supply, with TyrAc production under N_2_ supplemented with 1% CO_2_ reaching approximately 90% of that under air (Supplementary Results, Fig. S3, Tab. S4 and S5). This intrinsic O_2_ supply eliminates the need for extra O_2_ and/or CO_2_ supplementation under the tested conditions.

### Integrating biomass production and biotransformation improves sustainability

Whole-cell biotransformations commonly employ cells pre-cultivated to the exponential growth phase (OD_750_=1-2) and subsequently harvested and concentrated to the desired reaction density. However, biomass harvesting, concentration and medium replacement introduce additional processing steps and material consumption [18]. Therefore, at fixed pre-cultivation conditions, we investigated whether *Syn*_BVMO could be grown directly to the biomass density required for biotransformation, avoiding concentration and medium exchange steps. We compared cells concentrated from OD_750_ = 1 to OD_750_ = 5 with cultures grown directly to OD_750_ = 3, 4 and 5, assessing catalytic performance and process efficiency through the simple E-factor [18]. For the two workflows operating at OD_750_ = 5, we additionally calculated a complete E-factor (E-factor^+^) incorporating estimated grams of CO_2_ emitted associated with electricity consumption (Tab. S6).

The pre-cultivation strategy had little effect on the catalytic performance of *Syn*_BVMO. The specific activity of TyrAc remained relatively consistent across the tested biomass densities, reaching 5.44 U g_DCW_^−1^ in cultures grown directly to OD_750_ = 5 (Tab. S6, *p*= 0.77).

In contrast, the change in the biomass preparation strategy had pronounced beneficial effects. In fact, while the conventional workflow requires an approximately fivefold larger cultivation volume to obtain the biomass needed for biotransformation at OD_750_ = 5, starting cultivation at higher cell densities enables the same target density to be reached within an equivalent cultivation time. This allows the entire cultivation volume to be used directly for biotransformation. This approach reduced the E-factor and the E-factor^+^ by 6-fold and 5-fold, respectively, demonstrating that integrating biomass cultivation and biotransformation can simultaneously improve process efficiency and reduce its estimated environmental burden, without compromising catalytic performance (Tab. S6).

### Harnessing native UDP-glucose metabolism for whole-cell glycosylation

A second engineered *Synechocystis* strain, *Syn*_UGT, was generated using the same strategy as *Syn*_BVMO (see Methods). It expresses the UGT85A1 gene from *Arabidopsis thaliana*, producing a UDP-glycosyltransferase used to convert tyrosol into salidroside *in vitro* and in whole-cell *E. coli* systems [19-22]. *Syn*_UGT catalysed salidroside formation from externally supplied tyrosol and UDP-glucose, with product identity confirmed by NMR and mass spectrometry (Fig. S4, S5, Tab. S7). Notably, UDP-glucose was not consumed in preliminary biotranformations, indicating that the activated sugar donor is furnished by the primary cellular metabolism (Fig. S6). This enabled the glycosylation reaction without stoichiometric UDP-glucose addition or a dedicated regeneration module, overcoming a major constraint of glycosylation-based biocatalysis [6,23]. Unlike approaches relying on engineered UDP-glucose supply [7], this strategy exploits the native metabolism of the photosynthetic host.

We then evaluated *Syn*_UGT at initial biomass densities of OD_750_ = 5, 10 and 15 using 5 mM tyrosol. Salidroside accumulated at all cell densities, accompanied by tyrosol depletion. At OD_750_ = 15, salidroside reached approximately 5.8 mM (1.7 g L^-1^) after 48 h, approaching complete conversion of the supplied tyrosol (Fig. 4A).

**Figure 4.**
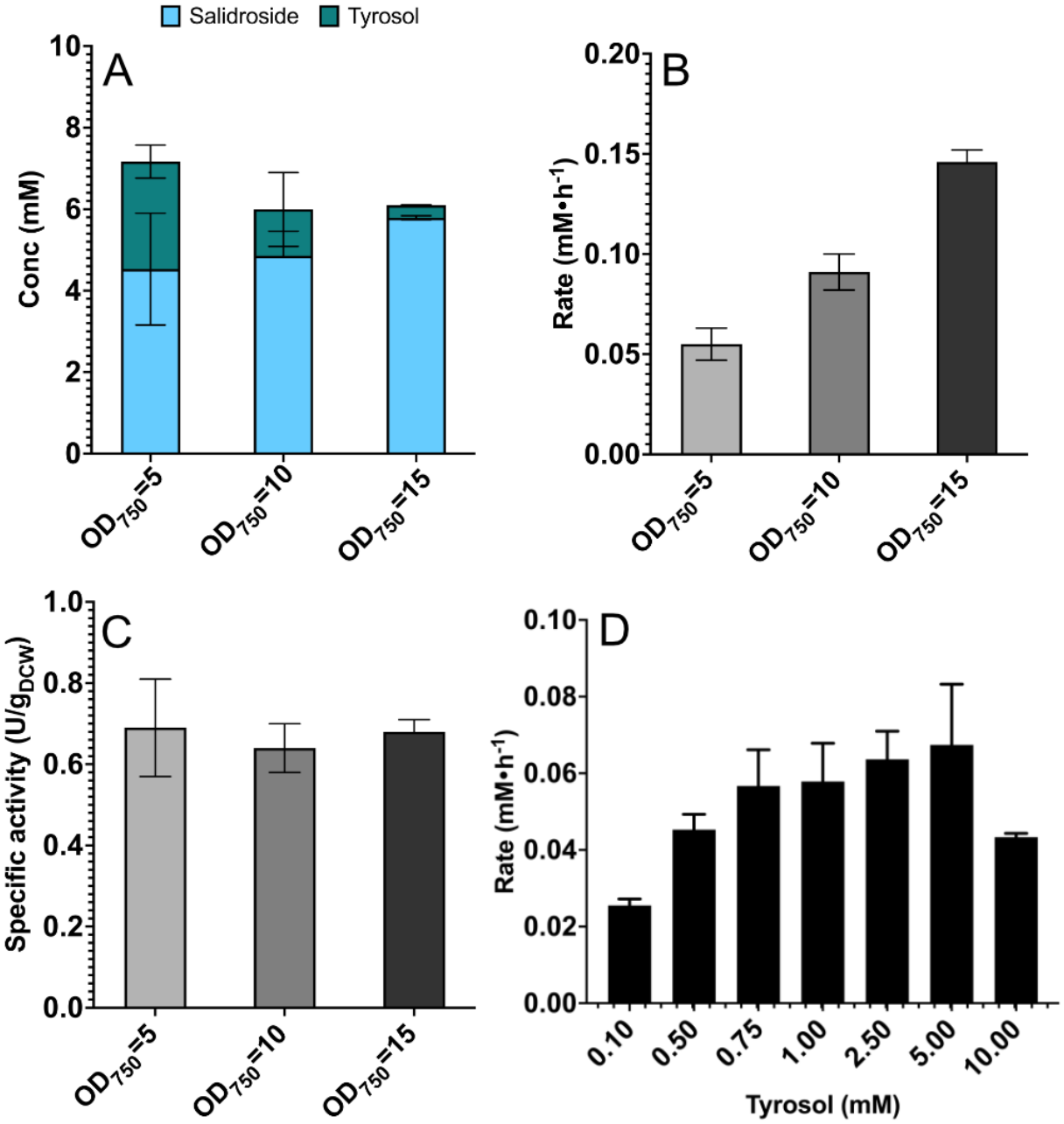
Effect of biomass density and tyrosol concentration on salidroside production by *Syn*_UGT. **(A)** Tyrosol consumption and salidroside formation after 48h of biotransformation at different ODs by *Syn_*UGT, supplemented with 5 mM tyrosol. **(B)** Rates and **(C)** specific activities calculated for each biotransformation reported in (A). **(D)** Initial salidroside formation rates as a function of tyrosol concentration at OD_750_ = 5, calculated over the first 3 h. Data are mean ± s.d. (n = 3 independent replicates).

Volumetric salidroside production rates changed with biomass density, increasing approximately 2.7-fold from OD_750_ = 5 to 15 (Fig.4B, Table S8). Specific activities remained comparable across conditions, indicating that increased biomass enhanced volumetric productivity without a detectable loss of biomass-specific activity (Fig.4C, Table S8). Within this range, high cell density therefore did not substantially compromise glycosylation performance.

We next examined the effect of initial tyrosol concentration at OD_750_ = 5 (Fig. 4D). Salidroside formation rates increased from approximately 0.02 mM h^−1^ at the lowest substrate concentration to 0.07 mM h^−1^ at 5 mM tyrosol, before declining to approximately 0.04 mM h^−1^ at 10 mM. Compared with the upstream reactions (Fig. 3A), glycosylation displayed the lowest measured rates, identifying it as a potential kinetic bottleneck in the cascade under the conditions tested (Fig. 1). This limitation highlights the need to balance glycosylation capacity with upstream substrate formation to improve overall cascade productivity.

### Integrating cultivation and biotransformation at higher scale in an internally illuminated photobioreactor

We investigated whether cultivation and biotransformation could be integrated in an internally illuminated stirred tank photobioreactor, based on the evidence that this geometry promotes a more homogeneous light distribution, thereby minimizing spatial variations in light intensity [10, 11].

*Syn*_BVMO and *Syn*_UGT were cultivated directly in the reactor, and biotransformations were initiated by substrate addition, without cell harvesting, concentration or medium exchange. Both modules were tested independently at a working volume of 500 mL and compared with 5 mL reactions, representing a 100-fold increase in reaction volume (Fig. 5A).

**Figure 5.**
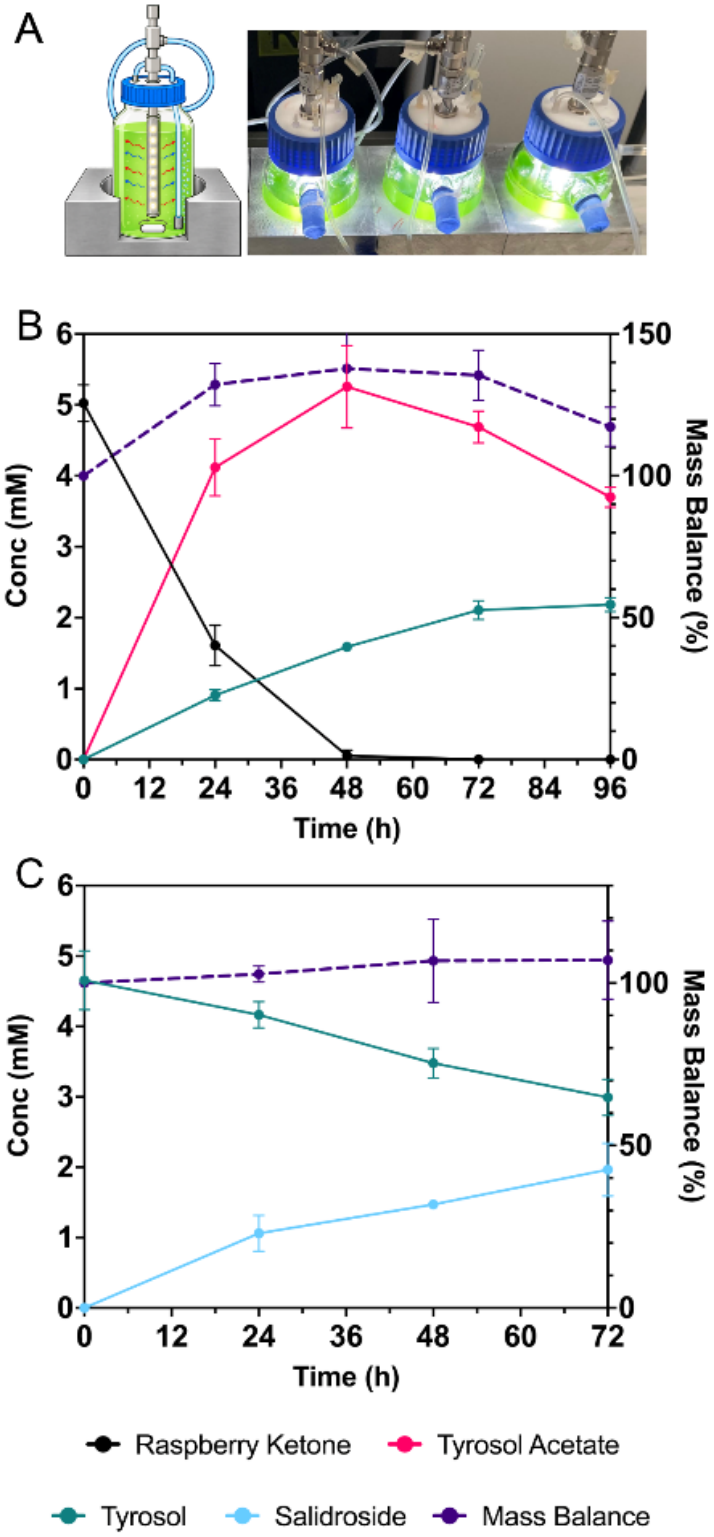
Integration of cultivation and whole-cell biotransformation in a 500 mL internally illuminated stirred-tank photobioreactor. **(A)** Schematic and photographs of the photobioreactor. **(B)** Time courses of raspberry ketone, TyrAc and tyrosol during biotransformation of 5 mM raspberry ketone by *Syn*_BVMO. **(C)** Time courses of tyrosol and salidroside during biotransformation of 5 mM tyrosol by *Syn*_UGT. Cells were cultivated directly in the reactor, and reactions were initiated by substrate addition at OD_750_ = 2.5. Light intensity was 300 µmol photons m^−2^ s^−1^. Data are mean ± s.d. (n = 2 independent replicates).

*Syn*_BVMO completely consumed 5 mM raspberry ketone within approximately 48 h (Fig. 5B). TyrAc accumulated at 5.5 mM before being consumed, while tyrosol progressively accumulated to approximately 2.6 mM. Thus, reactor-grown cells supported both recombinant oxyfunctionalization and endogenous ester hydrolysis without an intermediate biomass-concentration step. However, specific activities decreased relative to the 5 mL assays (Table 1): TyrAc and tyrosol formation activities declined by approximately 42% and 61%, respectively, indicating that further process optimization is required. *Syn*_UGT also remained active at 500 mL, producing approximately 2.0 mM salidroside (0.6 g L^−1^) within 72 h (Fig. 5C). Specific activity was comparable to that measured at 5 mL (1.23 ± 0.21 U g_DCW_^−1^, *p* =0,38).

**Table 1.** Biomass-specific activities of *Syn*_BVMO and *Syn*_UGT at 5 mL and 500 mL reaction volumes. Specific activities (U•gDCW^−1^) for TyrAc and tyrosol formation by *Syn*_BVMO and salidroside formation by *Syn*_UGT, calculated from the reactions shown in Fig. 5B,C (500 mL) and from 5 mL reactions performed under the conditions described in Fig. 3A and Fig. 4D, respectively, with an initial substrate concentration of 5 mM.

|  |  | **Specific activity (U/g<sub>DCW</sub>)** |  |  |
|  |  | **Tyrosol acetate** | **Tyrosol** | **Salidroside** |
|---|---|---|---|---|
| ***Syn*_BVMO (B)** | ***500 mL*** | 4.89±0.34 | 1.08±0.07 | – |
|  | ***5 mL*** | 8.44±0.92 | 2.80±0.14 | – |
| ***Syn*_UGT (C)** | ***500 mL*** | – | – | 1.23±0.21 |
|  | ***5 mL*** | – | – | 0.94±0.20 |

### Sequential whole-cell biotransformations enable salidroside production

Co-culture experiments highlighted the distinct operational requirements of upstream oxyfunctionalization and downstream glycosylation, which proved difficult to reconcile within a single reaction environment.

Specifically, the highest salidroside accumulation (0.24 mM) was achieved at 300 µmol photons m^−2^ s^−1^ with a 25:75 *Syn*_BVMO:*Syn*_UGT ratio (Supplementary Results and Fig. S7). The observed contrasting catalytic requirements motivated a sequential configuration to enable independent optimization of each module.

In the first stage, *Syn*_BVMO converted raspberry ketone in a 500 mL photobioreactor, providing both TyrAc and tyrosol. Raspberry ketone was depleted within approximately 48 h, and after 72 h the medium was transferred without intermediates purification, and glycosylation was evaluated in tubes and photobioreactor (Fig. 6A).

**Figure 6.**
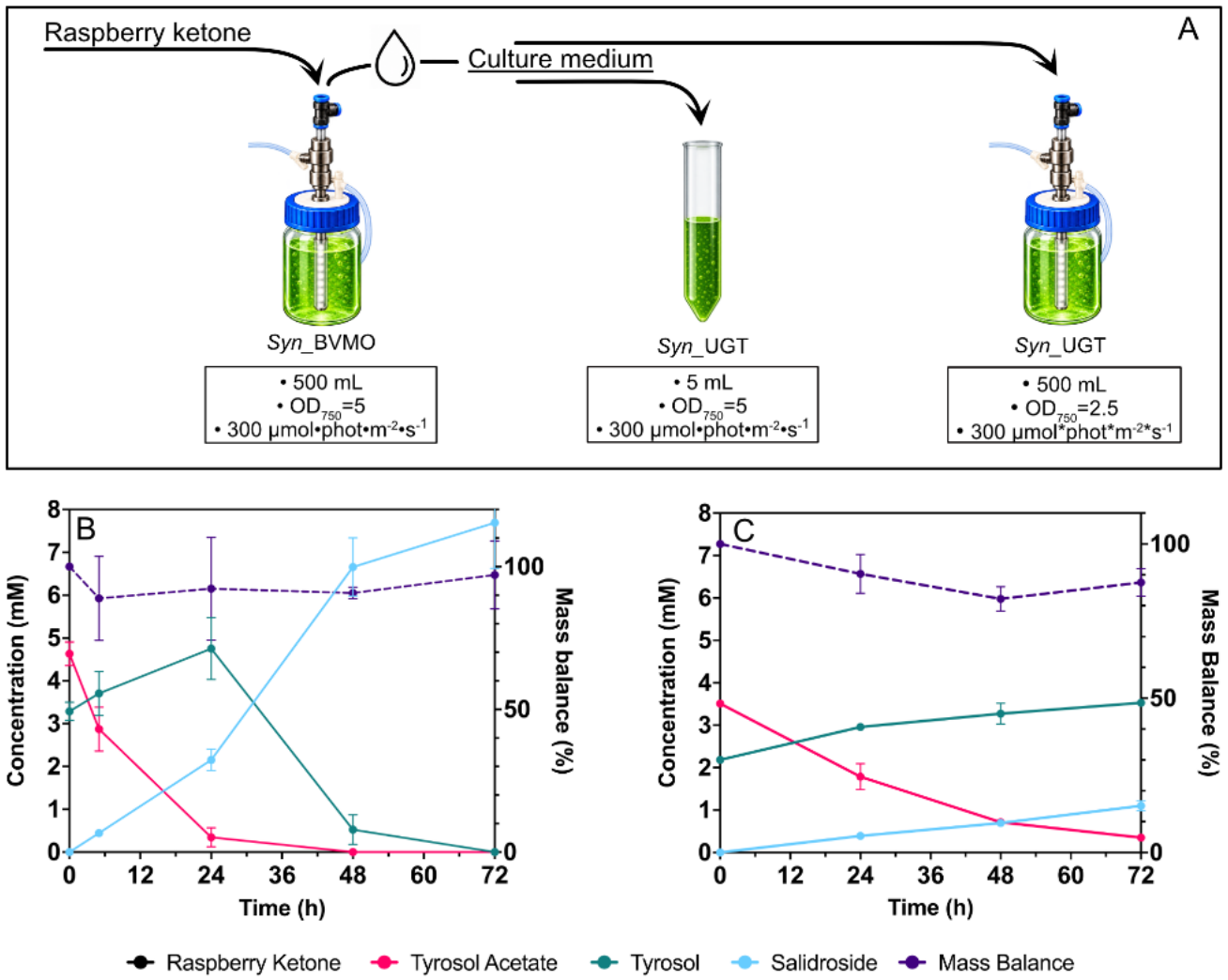
Sequential whole-cell biotransformation of raspberry ketone to salidroside using *Syn*_BVMO and *Syn*_UGT. **(A)** Schematic representation and parameters of the sequential biotransformation experiments. **(B)** Second stage: conversion of TyrAc and tyrosol in the transferred medium by *Syn*_UGT in 5 mL tubes at OD_750_ = 5 or **(C)** in a 500 mL photobioreactor at OD_750_ = 2.5 (1:3 dilution of medium). Concentrations of TyrAc, tyrosol and salidroside (left axis) and mass balance (right axis) are shown. Data are mean ± s.d. (n = 3 independent replicates).

In 5 mL tubes, *Syn_*UGT converted the transferred intermediates into approximately 7.8 mM salidroside within 72 h (2.3 g L^−1^), accompanied by near-complete depletion of TyrAc and tyrosol (Fig. 6B). Complete hydrolysis of TyrAc before transfer was therefore unnecessary for successful cascade operation. Salidroside formation was slower during the first 24 h, when TyrAc depletion coincided with tyrosol accumulation, and accelerated thereafter. The specific activity for salidroside production increased consistently, approximately doubling during the second 24 h intervals compared with the first (Table 2). This change may reflect a shift in the balance between tyrosol supply and glycosylation, although the available data do not establish the underlying mechanism or demonstrate direct inhibition of UGT by TyrAc.

**Table 2.** Specific activity of salidroside formation by *Syn_*UGT in sequential biotransformations. Specific activity (U g_DCW_^−1^) in the second-stage reactions shown in Fig. 6B,C. For the 5 mL reaction **(B)**, specific activity was calculated separately over 0–24 h (TyrAc present in the culture medium) and 24–48 h (after its near-complete depletion). For the 500 mL reaction **(C)**, activity was calculated over 0–24 h.

| **Figure** | **Strain** | **Salidroside production specific activity (U/g<sub>DCW</sub>)** |  |
|---|---|---|---|
| **6B** | *Syn*_UGT | 0.62±0.06 (0-24 hours) | 1.30±0.17 (24-48 hours) |
| **6C** | *Syn*_UGT | 0.23±0.01 (0-24 hours) |  |

The second stage also produced salidroside in the photobioreactor, reaching approximately 1.1 mM (0.3 g L^−1^) after 72 h (Fig. 6C). However, its initial biomass-specific activity was approximately 63% lower than the reaction in 5 mL tubes (Table 2). This trend suggests that the balance between TyrAc hydrolysis and tyrosol availability influences downstream glycosylation kinetics.

### Substrate diversification expands the product scope of the photosynthetic platform

To assess the versatility of the individual catalytic modules beyond the presented cascade, we tested raspberry ketone glucoside (RKG) and cinnamyl alcohol as alternative substrates for *Syn_*BVMO and *Syn*_UGT, respectively. The proposed pathway involves Baeyer–Villiger oxidation of RKG to the corresponding glycosylated acetate by *Syn*_BVMO, followed by endogenous hydrolysis to produce icariside D2 (Fig. 7A). Icariside D2 accumulated, up to 2.8 mM (0.8 g L^-1^) (Fig. 7C). Notably, a chromatographic signal provisionally assigned to the ester intermediate was also detected. However, its identity and concentration could not be confirmed, as no authentic standard was available.

**Figure 7.**
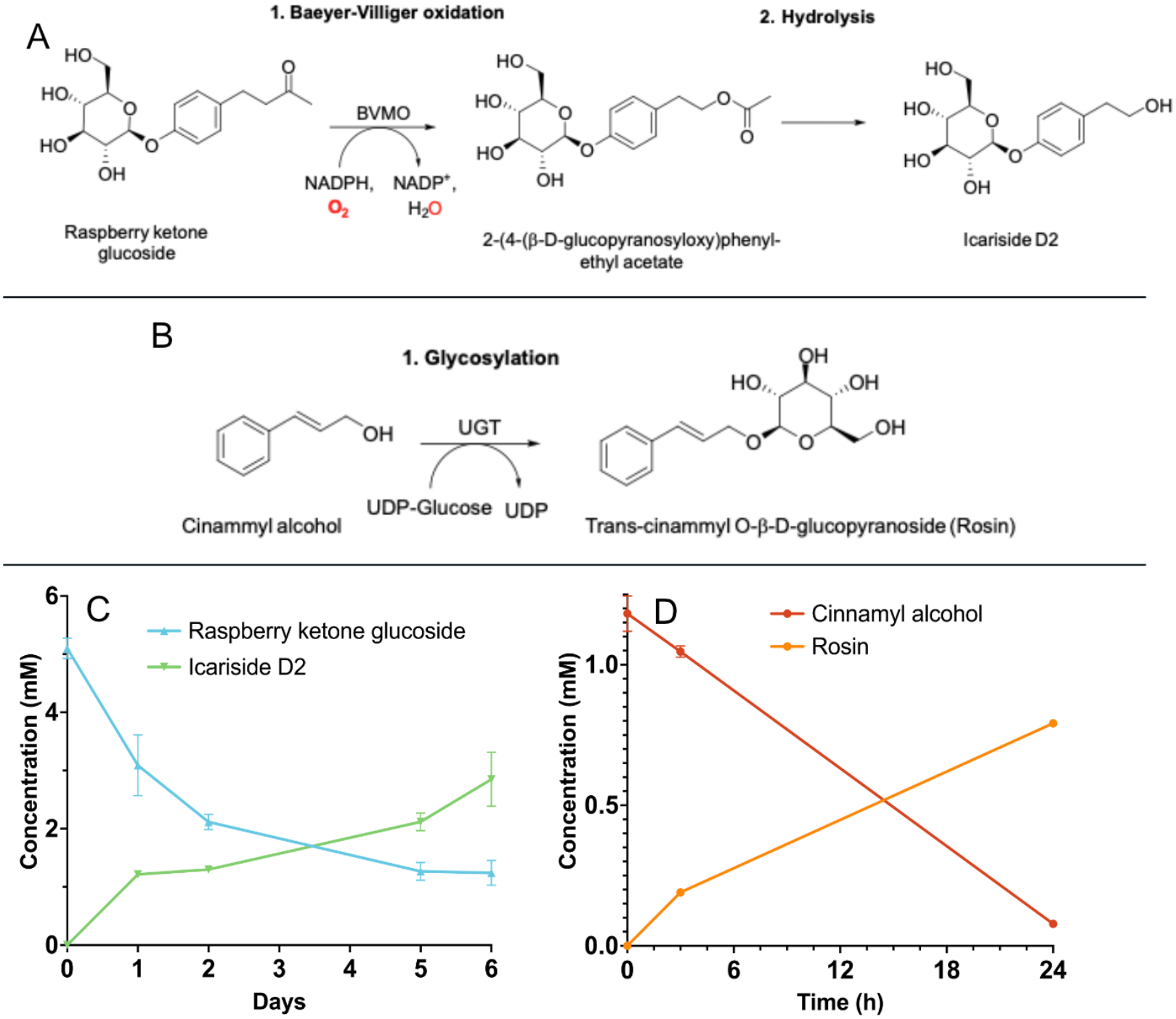
Biotransformations of raspberry ketone glucoside to icariside D2 by *Syn*_BVMO and of cinnamyl alcohol to rosin by *Syn*_UGT. **(A)** Reactions involving *Syn_*BVMO in the Baeyer–Villiger oxidation of raspberry ketone glucoside (RKG) to 2-(4-(β-D-glucopyranosyloxy)phenyl)ethyl acetate, followed by hydrolysis to yield icariside D2. **(B)** Reaction involving *Syn_*UGT in the glycosylation of cinnamyl alcohol to rosin. **(C)** Time-course profiles of RKG consumption and icariside D2 accumulation during six-days whole-cell biotransformations performed at initial RKG concentrations of 5 mM. **(D)** Time-course profile of cinnamyl alcohol (1 mM initial concentration) consumption and rosin production. Both biotransformations were performed under continuous light illumination of 150 µmol photons •m^−2^ •s^−1^. Data are mean ± s.d. (n = 3 independent replicates).

*Syn*_UGT similarly was able to glycosylate cinnamyl alcohol to produce the glycosylated derivative, rosin ((2E)-3-Phenylprop-2-en-1-yl β-D-glucopyranoside, Fig. 7B). The product was observed at a concentration up to 0.8 mM (0.24 g L^-1^, Fig. 7D).

## DISCUSSION

The results presented here establish a photosynthetic whole-cell platform for the production and diversification of high-value aromatic compounds, while identifying key biological and process-level factors that govern its performance. We demonstrated how host-enzyme compatibility, cellular physiology, biomass loading, light distribution and reactor design can be jointly exploited to translate individual photosynthetic transformations into an integrated, modular biocatalytic process. Importantly, this approach couples photosynthetically-supported oxyfunctionalization with endogenous sugar-donor metabolism while identifying process configurations that improve resource efficiency without requiring additional genetic modifications.

Building on the selected biotransformation process, we found that host selection strongly influences whole-cell catalytic performance, with *Synechocystis* emerging as the more effective chassis [24, 25]. Despite very limited catalytic performance, at least for the oxyfunctionalization explored here, the formation of an extracellular product demonstrates the feasibility of whole-cell biocatalysis also in this eukaryotic microalga. Enzyme expression and/or stability appear to constrain conversion, while substrate accessibility through the cell wall and plasma membrane may be overcome by permeabilization or exploitation of transient permeability during auto sporulation [26]. Moreover, the improved performance of thylakoid-targeted *Pp*BVMO highlights that intracellular enzyme localization can influence catalysis in the eukaryote, likely improving access to photosynthetically regenerated reducing equivalents. These observations provide guidance for future efforts to expand the biocatalytic applications of this microalga.

In *Synechocystis*, whole-cell productivity depends on the interplay between substrate loading, biomass concentration and cellular physiology. Increasing substrate or biomass concentration does not necessarily translate into proportionally higher productivity. As a matter of fact, oxyfunctionalization and hydrolysis occurring in *Syn*_BVMO (as well as glycosylation and hydrolysis in *Syn*_UGT) responded differently to substrate availability, indicating that conditions favouring one reaction may alter intermediate accumulation rather than accelerate the complete cascade. Substrate concentration must therefore be balanced against the catalytic capacity of the cells. Importantly, in engineered whole-cell catalysts, this capacity depends not only on the recombinantly produced enzyme(s), but also on the entire enzymatic complement of the host, which can contribute to substrate conversion and product formation [24, 27].

Integrating cultivation and biotransformation can improve process efficiency while reducing material inputs [28, 29]. Growing the cyanobacterial biocatalyst directly to the reaction density largely preserved biomass-specific activity while reducing the E-factor^+^ by sixfold (Tab. S6). This result shows that separating biomass preparation from catalytic operation can impose a substantial material burden without providing a corresponding catalytic benefit. Direct integration simplifies process operation and furnishes a promising starting point for scale-up, if cultivation conditions maintain the desired activity and product profile.

Reactor design must match cellular and catalytic requirements. Lab-scale biotransformation experiments showed that light delivery, gas composition and biomass loading influence conversion, with improved light distribution offering a route to higher productivity without necessarily increasing biomass or introducing further genetic modifications [29,30]. Moreover, the higher biomass-specific activity observed in vials and the efficient oxyfunctionalization achieved in the flat-panel photobioreactor highlight the importance of reactor geometry in maintaining catalytic performance at increased biomass densities and working volumes. In a 500 mL internally illuminated stirred-tank photobioreactor, integrated cultivation-biotransformation maintained biomass-specific activities within the same order of magnitude as small-scale assays. Although oxyfunctionalization and hydrolysis remained slower than their best small-scale benchmarks, both were productive and glycosylation activity was preserved. Additionally, the ability to sustain oxygen-dependent catalysis through photosynthetic O_2_ evolution represents an intrinsic advantage of the platform, potentially reducing gas-supply requirements and associated operating costs. On the whole, these results establish a basis for further optimization of light distribution, mixing, gas supply and operating conditions.

The distinct operating requirements of the upstream and downstream modules, which proved difficult to reconcile in co-culture, highlight the value of decoupling their operation. Independent adjustment of intermediate loading, medium-transfer timing, substrate feeding and reaction endpoints could better match substrate availability to the catalytic capacity of each strain, limiting intermediate accumulation and improving overall conversion. On the other hand, the sequential configuration provides a flexible route from raspberry ketone to salidroside. The production of 2.3 g L^−1^ salidroside in 5 mL reactions with near-complete conversion demonstrates the feasibility of combining the engineered strains through direct medium transfer, without intermediate isolation or external UDP-glucose addition [6]. Although the 500 mL scale requires further optimization at the increased working volume, this configuration provides a flexible process architecture to overcome the reaction-balancing limitations of co-cultivation and advance integrated photosynthetic production of glycosylated compounds.

The ability of *Syn*_UGT to sustain gram-per-liter salidroside production without external UDP-glucose supplementation or a dedicated heterologous donor-regeneration system represents a significant advance in photosynthetic whole-cell biocatalysis. By coupling recombinant glycosylation to the endogenous metabolic capacity of an autotrophic host, this strategy potentially simplifies donor supply and reduces process inputs [19, 31]. Although *Syn*_UGT mediated glycosylation remained the slowest step in the proposed cascade, its sustained activity at high product concentrations provides a foundation for exploiting endogenous sugar-donor metabolism in the production of structurally diverse glycosides.

Finally, substrate flexibility expands the platform’s chemical output [24]. Conversion of raspberry ketone glucoside (RKG) to icariside D2 (reaching 0.8 g L^−1^) and of cinnamyl alcohol to rosin (reaching 0.24 g L^-1^), demonstrates that the engineered catalysts can process different substrates without further strain engineering. These biotransformations demonstrate that the panel of molecules accessible through each module of the photosynthetic platform can be diversified by changing the substrate without further strain engineering. Beyond accommodating a bulkier substrate, the same whole-cell catalyst enables the production of a structurally distinct glycosylated phenolic compound, extending its application beyond the presented cascade process. These findings motivate further exploration of different aromatic ketones as precursors to diverse functional alcohols, and their further glycosylation, thereby enlarging the panel of high value phenolic derivatives.

From a manufacturing perspective, these findings support a shared photosynthetic production platform in which strain engineering, cultivation, reactor operation and substrate selection can be combined to diversify chemical output. More broadly, the study demonstrates that photosynthetic whole-cell biocatalysis can be advanced not only through enzyme and strain optimization, but also through coordinated control of host compatibility, cellular physiology, cultivation and process configuration, providing a foundation for flexible and potentially more resource-efficient production of high-value phenolic derivatives.

## METHODS

### Kits and reagents

Tyrosol was purchased at Cayman Chemical (Ann Arbor, MI, USA); tyrosol acetate was purchased from Biosynth (Staad, Switzerland); salidroside was purchased from Chemodex (San Gallo, Svizzera); raspberry ketone, acetonitrile and Guillard’s (F/2) Marin Water Enrichment Solution were purchased from Merck (Darmstadt, Germania); benzophenone was purchased from Thermo Fisher Scientific (Waltham, MA, USA). All kits, restriction enzymes for cloning, and all the other items were purchased from Thermo Fisher Scientific (Waltham, MA, USA).

### Genetic engineering of *Synechocystis* and *Nannochloropsis oceanica* strains

The coding sequences for the *Cm*BVMO protein from *Cyanidioschyzon merolae*, (GenBank no BAM80902.1; [12] and for the UGT85A1 protein from *Arabidopsis thaliana* (GenBank no. AAL91228.1) were cloned into the integrative vector pSuperP560_UniversalVector [32] in between the NcoI and NotI sites so as to permit the expression of C-terminal His-tagged proteins. Obtained plasmids (pSuperP_*Cm*BVMO and pSuperP_UGT85A1) were employed to generate the transgenic strains *Syn*_BVMO and *Syn*_UGT as previously described (Loprete at al., 2025). Protein expression was confirmed by colony PCR and Western blot analysis respectively (Fig. S1). All *Synechocystis* strains were cultivated in the standard medium BG1 in continuous shaking (150 rpm) and under constant light illumination (50 μmol photons m^−2^ s^−1^).

The *Nannochloropsis oceanica* TdTomato strain (IMET1) was kindly provided by Prof. Sarah D’Adamo (Wageningen University). Cultures of *N. oceanica* were grown and maintained in sterile F/2 PLUS medium, in flask equipped with vented caps to facilitate gas exchange and incubated with continuous agitation (100rpm) at 100 µmol photons m^−2^ s^−1^, with a 12 h light/12 h dark photoperiod, at 22°C.

The above-mentioned coding sequences for the His-tagged *Cm*BVMO and *Pp*BVMOY160H, as such or fused to the N-terminal signal peptide cTPLHCX1 (GenBank no TFJ87946.1), were cloned into a modified version of the plasmid pCpTE_YFP_TdT [16], yielding the plasmids pCpTE_*Pp*BVMO_Y160H, pCpTE_*Pp*BVMO_Y160H_LHCX1, pCpTE_*Cm*BVMO and pCpTE_*Cm*BVMO_LHCX1. The complete engineering process is reported in the Supplementary Methods section.

The transgenic *Nannochloropsis oceanica* strains were generated by homology-directed repair (HDR), as previously described by [16]. Fluorescence-based screening of transgenic colonies on agar plates was performed as described by [33]. Colonies identified as positive by PCR were subsequently re-streaked onto F/2 agar plates and expression of the trangenes was confirmed by Western Blot (Fig. S2). The resulting strains were named *Noc_Pp*BVMO_Y160H, *Noc_Pp*BVMO_Y160H_LHCX1, *Noc_Cm*BVMO and *Noc_Cm*BVMO_LHCX1.

### Strain cultivation and biomass preparation

For biotransformations in 5 mL tubes, cells were pre-cultivated in cylindrical glass bottles containing 500 mL of sterile BG11 medium supplemented with kanamycin (50 µg mL^−1^). Bottles were inoculated at an optical density (OD_750_) of 0.05. Cultures were grown at 30 °C under continuous illumination of 125 µmol photons m^−2^ s^−1^ with continuous bubbling at a flux of 0.7 L min^−1^.To test the effect of pre-cultivation system on biotransformation, *Syn*_BVMO was cultivated to early exponential phase (OD_750_ between 0.8 and 1) either in 300 mL Erlenmeyer flasks under orbital shaking and constant illumination, or in glass tubes in a 30 °C water bath with continuous air bubbling and constant illumination (200–250 µmol photons m^−2^ s^−1^). Standard biotrasformations were performed employing cells grown at an OD_750_ = 0.8-1.5, collected by centrifugation (5,500 × g, 20 min) and resuspended in fresh sterile BG11 to reach the required optical density. For biotransformations performed with non-concentrated biomass, cells were transferred directly from the cultivation system to the photobioreactor without harvesting or changing medium.*N. oceanica* biotransformations were performed employing cells at initial OD_750_ of 0.5 or concentrated to reach the initial OD_750_ of 5, under continuous orbital shaking in 1% CO_2_, under constant light illumination of 150 µmol photons m^−2^ s^−1^

### Small-scale biotransformations

Small-scale biotransformations (up to 96 h) were performed without antibiotics in a custom-built photobioreactor (PBR), consisting of a thermostatically controlled (30°C) Plexiglas water bath holding six glass reactors (5 mL working volume, Fig. S8). Reactors were continuously aerated with humidified, unfiltered air (~30 ml min^−1^) and illuminated continuously by two white LED sources on either side.

Cell suspensions were transferred into the glass reactors and acclimated for 5 min under the experimental conditions after which the substrate was added (t = 0). Substrates raspberry ketone or tyrosol were dissolved in DMSO (2M solution stock solution). For experiments investigating the effect of gas composition on biotransformation performance, three gas conditions were tested: pure CO_2_, pure N_2_, and a mixture containing 1% CO_2_ in N_2_. Under these conditions, the gas flow rate was set to 50 times the reaction volume per minute, and the gas was supplied for 20 min before substrate addition.

*N. oceanica* biotransformations were carried out in 25mL flasks (5mL working volume) with F/2 PLUS medium, continuous agitation (100rpm) at 100 µmol photons m^−2^ s^−1^ with a 12 h light/12 h dark photoperiod, or continuous light, and 22°C.

### Scale-up in flat-panel PBR and 0.5 L photobioreactors

Biotransformations in the flat-panel PBR were performed at OD_750_=5 with a working volume of 120 mL; mixing was provided by air bubbling (Figure 3I), light was maintained at 200 µmol photons •m^−2^ •s^−1^ and temperature at 30 °C.).

The 500 mL L photobioreactor was purchased by Idea Bioprocess Technology srls (Bergamo, Italy, Figure 5A); bubbling was maintained at 1.1 L/min and light at 150 µmol photons m^−2^ s^−1^, during cultivation, and 300 µmol photons m^−2^ s^−1^, during biotransformation. The temperature was set at 30°C. The substrate was added after 72h.

### Sample preparation and HPLC analysis

Aliquots (60 µL) were withdrawn from each reactor, immediately frozen in liquid nitrogen and stored at −20 °C until analysis. Samples were then centrifuged (13,000 *× g*, 15 min) to remove cells, and 40 µL of supernatant were mixed with 80 µL of 100% methanol containing 1 mM benzophenone (Thermo scientific, 99%) as internal standard. After a second centrifugation (13000 × *g*, 25 min), 120 µL of supernatant were transferred to HPLC vials.

Samples were analyzed using either an Agilent 1100 Series HPLC system employing a Nucleosil 100 C18 column (250 × 4.6 mm, 5 µm), or a Shimadzu Nexera LC system equipped with a NUCLEODUR C18 column (150 × 3.0 mm, 3 µm; Macherey-Nagel, Germany). Both methods employed water (A) and acetonitrile (B), each containing 0.1% (v/v) formic acid. The Agilent system operated at 1.0 mL min^−1^ with a 30 min gradient: 1% B (0–4 min), 1–100% B (4–18 min), 100% B (18–20 min), followed by re-equilibration at 1% B (21–30 min). The Shimadzu system, used for biotransformations performed in 1 mL vials, flasks, and flat panel photobioreactors, employed a shorter gradient from 1 to 100% B over 4 min, followed by 0.5 min at 100% B and a gradient to 1% B over 0.5 min. All substrates and biotransformations products were quantified using calibration curves prepared from the purchased standard molecules (0.05–10 mM, at least six concentration levels, each in triplicate). Standards were processed identically to experimental samples, including centrifugation and internal standard addition, and analyzed under the same chromatographic conditions. Concentrations were calculated by linear regression of normalized peak areas against standard concentrations. At least four calibration standards were analyzed alongside each experimental batch to ensure accurate quantification.

### Structural characterisation by MS and NMR

The identity of the metabolites was confirmed by mass spectrometry with direct sample introduction. For salidroside and icariside, culture aliquots were centrifuged twice (13,000 × *g*, 15 min) and the clarified supernatant was analysed directly. For icariside, aliquots were clarified by the two centrifugations, and the supernatant was extracted with methanol (1:2, v/v supernatant:methanol), which also precipitated residual macromolecules and proteins. Analyses were performed on a Waters RADIAN ASAP compact single-quadrupole mass spectrometer (Waters Corporation, Milford, MA, USA) and acquired in negative-ion mode (Fig. S5).

Salidroside and icariside D2 were isolated from the culture medium of biotransformations, by the HPLC protocol previously described, followed by lyophilisation and resolubilisation in DMSO-*d*_6_; NMR experiments were performed at 298K on a Bruker Avance NEO 600 MHz instrument equipped with a 5 mm TCI cryoprobe with gradients, operating at 600.13 MHz for 1 H and 150.90 MHz for 13 C; chemical shifts (δ) are reported in units of ppm relative to the 1 H residual signal in DMSO-d6 (2,49 ppm, Fig. S4 and Tab. S7). Data processing was performed on a workstation using the TOPSPIN 4.2 software. 1 H one-dimensional spectra were acquired with 16 transients, 8196.72 Hz spectral width, and 32K data points, using a repetition delay of 60 sec. Proton resonance assignments were obtained using 2D homonuclear correlation spectroscopy (DQF–COSY) and 2D heteronuclear correlation spectroscopy (1 H-13 C multiplicity edited HSQC) with standard Bruker sequences and gradient coherence selection, and obtained signals assigned.

### Calculation of reaction rates and biomass catalytic efficiency

The reaction rate was calculated from the change in product concentration over time. Specific activity was determined by normalizing the product formation rate to the cell dry weight (DCW): (C_t1_-C_t0_)/(Δt _DCW_), where C_t1_ and C_t0_ are the product concentrations expressed in μmol L^−1^ at times t1 and t0, respectively. Δt is expressed in minutes, and Dry Cell Weight (DCW) was estimated from the working l OD_750_, using a conversion factor of 0.24 g_DCW_ L^−1^ per unit of OD_750_. Specific activity was expressed in 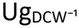.

### Sustainability metrics calculations

The E-factor was calculated as the ratio of the total mass of waste to the mass of the desired product. The waste mass included water, BG11 medium, inoculated biomass and substrate, with the contributions of each component accounted for in both the pre-cultivation and biotransformation stages. Tyrosol acetate and tyrosol were considered as products. E-factor^+^ was calculated in the same way, but it included the electric power consumed during both cultivation and biotransformations. Electric power consumption was expressed as the equivalent amount of CO_2_, considering that 1 kW produces 242 g of CO_2_ [18].

## ACKOWLEDGEMENTS

The work was supported by funding from the Department of Biology, University of Padova (project BIRD221528/22 to E.B), that also provided the equipment of the Plant Genome Editing and Phenotyping Facility for algae and cyanobacteria cultivation. The European Molecular Biology Organization (EMBO) is acknowledged for funding a short-term fellowship to G.L. (EMBO Scientific Exchange Grant nr. 10960). The authors acknowledge the NMR facility at the Department of Chemical Sciences, University of Padova for technical support and assistance with NMR data acquisition. University of Padova has filed a patent related to the contents of this study, with G.L. and E.B listed as inventors. The remaining authors declare no conflict of interest.

## AUTHOR CONTRIBUTIONS

G.L. and E.B. conceived the project, designed the experiments and wrote the manuscript. G.L. performed all experiments and analysed the data. A.P., A.S. and I.M. assisted with the experiments involving Nannochloropsis oceanica, supervised by G.P.. A.A. assisted with all biotransformation experiments involving Synechocystis strains, except for those performed in the flat-panel photobioreactor, which were carried out with the assistance of P.E.. L.M.-Y., G.P., T.M. and R.K. contributed to scientific discussions and manuscript revision.

## REFERENCES

1. Sirirungruang, S., Barnum, C. R., Shih, P. M. & Tang, S. N. Natural Product Reports Plant glycosyltransferases for expanding bioactive glycoside diversity. Nat. Prod. Rep. 40, 1170–1180 (2023).

2. He, B., Bai, X., Tan, Y., Xie, W., Feng, Y., & Yang, G. Y. Glycosyltransferases: Mining, engineering and applications in biosynthesis of glycosylated plant natural products. 7, 602–620 (2022). Synth Syst Biotechnol 7, 602–620.

3. Vasudevan, U. M. & Lee, E. Y. Flavonoids, terpenoids, and polyketide antibiotics: Role of glycosylation and biocatalytic tactics in engineering glycosylation. Biotechnol. Adv. 41, 107550 (2020).

4. Ati, J., Lafite, P. & Daniellou, R. Enzymatic synthesis of glycosides: from natural O- and N-glycosides to rare C- and S-glycosides. Beilstein J. Org. Chem. 13, 1857–1865 (2017).

5. Feng, Y. et al. Advances in engineering UDP-sugar supply for recombinant biosynthesis of glycosides in microbes. Biotechnol. Adv. 41, 107538 (2020).

6. Mejia-Otalvaro et al. Sustainable Natural Product Glycosylation: A Critical Evaluation of Biocatalytic and Chemical Approaches. ChemSusChem vol. 18,20 (2025)

7. Zhou, X. et al. Efficient Biosynthesis of Salidroside via Artificial in Vivo enhanced UDP-Glucose System Using Cheap Sucrose as Substrate. ACS Omega 9(20) 22386–22397 (2024).

8. Liang, K. et al. Salidroside: An Overview of Its Promising Potential and Diverse Applications. Pharmaceuticals 17, 1703 (2024).

9. Malihan-Yap, L., Domínguez de Maria, P., & Kourist, R. Toward Sustainability: Intensification of Light-Driven Whole Cell Biocatalysis. ChemBioChem 27.8 (2026): e70320.

10. Hoschek, A., Bühler, B. & Schmid, A. Stabilization and scale-up of photosynthesis-driven ω-hydroxylation of nonanoic acid methyl ester by two-liquid phase whole-cell biocatalysis. Biotechnol. Bioeng. 116, 1887–1900 (2019).

11. Hobisch, M., Spasic, J., Malihan-yap, L. & Barone, D. Internal Illumination to Overcome the Cell Density Limitation in the Scale-up of Whole-Cell Photobiocatalysis. ChemSusChem 14(15) 3219–3225 (2021).

12. Beneventi, E., Niero, M., Motterle, R., Fraaije, M. & Bergantino, E. Discovery of Baeyer – Villiger monooxygenases from photosynthetic eukaryotes. J. Mol. Catal. B Enzym. 98, 145–154 (2013).

13. Assil-Companioni, L. et al. Engineering of NADPH Supply Boosts Photosynthesis-Driven Biotransformations. ACS Catal. 10 (20), 11864–11877 (2020).

14. Guo, Y. et al. A modular synthetic biology toolkit unlocks metabolic engineering of the industrially relevant alga Nannochloropsis. Adv. Biotechnol. 4(1),2 (2026)

15. Guo, L. et al. Genome assembly of Nannochloropsis oceanica. Commun. Biol. 2(1),249 (2019).

16. Südfeld, C., Pozo-Rodríguez, A., Díez, S. A. M., Wijffels, R. H., Barbosa, M. J., & D’Adamo, S. The nucleolus as a genomic safe harbor for strong gene expression in Nannochloropsis oceanica. Molecular plant, 15(2), 340–353(2022)

17. Giovagnetti, V., & Ruban, A. V. The evolution of the photoprotective antenna proteins in oxygenic photosynthetic eukaryotes. Biochem. Soc. Trans. 46, 1263–1277 (2018).

18. Grimm, S. H. C. & Kourist, R.Towards high atom economy in whole-cell redox biocatalysis: up-scaling light-driven cyanobacterial ene-reductions in a flat panel photobioreactor. Green Chem. 27, 2907–2920 (2025).

19. Li, G., et al. (2024). Highly efficient biosynthesis of salidroside by a UDP-glucosyltransferase-catalyzed cascade reaction. Biotechnology Letters, 46(2), 173–181. (2024)

20. Zeng, W. et al. Engineering Escherichia coli for Efficient De Novo Synthesis of Salidroside. J. Agric. Food Chem. 72, 28369–28377 (2024).

21. Zhao, M., Liu, K., Chen, X., Zheng, G., Liu, Z., & Zheng, Y. Engineering Plasmid-Free Escherichia coli via Synergistic Metabolic Tuning and Fermentation Optimization for High-Titer Salidroside Biosynthesis. Biotechnol. Bioeng. 123(4), 1011–1021 (2026).

22. Li, C. et al. Adaptive Laboratory Evolution for Enhanced Tyrosol Tolerance Enables High-Titer Salidroside Production in Escherichia coli. ACS Synth. Biol. 15, 2097–2106 (2026).

23. Mestrom, L. e tal. Leloir lycosyltransferases in applied biocatalysis: A multidisciplinary approach. Int. J. Mol. Sci., 20(21), 5263 (2019).

24. Jodlbauer, J., Rohr, T., Spadiut, O., Mihovilovic, M. D. & Rudroff, F. Biocatalysis in Green and Blue: Cyanobacteria. Trends Biotechnol. 39, 875–889 (2020).

25. Melis, A., Hidalgo Martinez, D. A., & Betterle, N. Perspectives of cyanobacterial cell factories. Photosynth. Res. 162(2), 459–471 (2024)

26. Gee, C. W. et al. Implicating the red body of Nannochloropsis in forming the recalcitrant cell wall polymer algaenan. Nat. Commun. 15, 5456 (2024).

27. Erdem, E. et al. Photobiocatalytic oxyfunctionalization with high reaction rate using a Baeyer–Villiger monooxygenase from Burkholderia xenovorans in metabolically engineered cyanobacteria. ACS catalysis, 12(1), 66–72 (2022).

28. Sheldon, R. A. The E factor 25 years on: the rise of green chemistry and sustainability. Green Chem. 19, 18–43 (2016).

29. Malihan-Yap, L. et al. (2025). Light-driven photobiocatalytic oxyfunctionalization in a continuous reactor system without external oxygen supply. ACS Sustain. Chem. Eng. 13(10), 3939 (2025).

30. Benner, P. et al. Lab - scale photobioreactor systems: principles, applications, and scalability. Bioprocess Biosyst. Eng. 45, 791–813 (2022).

31. Fan, B., Chen, T., Zhang, S., Wu, B., & He, B. Mining of efficient microbial UDP-glycosyltransferases by motif evolution cross plant kingdom for application in biosynthesis of salidroside. Scientific Reports, 7(1), 463 (2017).

32. Loprete, G., Rubert, D., Bellusci, F., Lončar, N., Fraaije, M. W., & Bergantino, E. Greening the production of indigo blue exploiting light and a recombinant Synechocystis sp. PCC6803 strain expressing the enzyme mFMO. Microb. Biotechnol. 18(5), e70146 (2025).

33. Michelberger, T., Mezzadrelli, E., Bellan, A., Perin, G. & Morosinotto, T. The xanthophyll cycle balances photoprotection and photosynthetic efficiency in the seawater alga Nannochloropsis oceanica. Plant Physiol. 198, 1–15 (2025).

34. Allahverdiyeva, Y. et al. Interplay between Flavodiiron Proteins and Photorespiration in Synechocystis sp. PCC 6803, J. Biol. Chem. 286, 24007–24014 (2011).

35. Zavřel T, Očenášová P, Č. J. Phenotypic characterization of Synechocystis sp. PCC 6803 substrains reveals differences in sensitivity to abiotic stress. PLOS ONE 12(12): e0189130 (2017).

