## Supplementary_Information for "Engineering Modular Photosynthetic Whole-Cell Cascades to Produce High-Value Phenolic Derivatives"



**Supplementary Methods**

Construction of plasmids for transgenesis in *Nannochloropsis oceanica* ... 2

**Supplementary Results**

Photosynthesis-driven oxyfunctionalization without external oxygen supply ... 2
Balancing upstream oxyfunctionalization and downstream glycosylation in a photosynthetic co-culture ... 3

**Supplementary Figures**

**Fig. S1**. Western-Blot analysis of protein extracts from transgenic *Synechocystis* strains ... 4
**Fig. S2**. Western-Blot analysis of protein extracts from transgenic *Nannochloropsis oceanica* strains ... 4
**Fig. S3**. Effect of gas composition on TyrAc production by *Syn*_BVMO ... 5
**Fig. S4**. NMR analysis of salidroside and icariside D2 produced by whole-cell biotransformation ... 6-7
**Fig. S5**. MS analysis of biotransformations culture medium produced by *Syn*_UGT ... 8
**Fig. S6.** *Syn*_UGT whole-cell biotransformation in the presence of UDP-glucose and tyrosol ... 8
**Fig. S7**. Effect of co-culture composition and light intensity on salidroside production ... 9
**Fig. S8.** Photobioreactor setup for small scale biotransformations ... 9

**Supplementary Tables**

**Tab. S1**. Effect of biomass concentration on specific activities and rates of products formation ... 10
**Tab. S2**. TyrAc and tyrosol from biotranformations by *Syn*_BVMO performed in vials and flasks ... 10
**Tab. S3**. Production rates and specific activities of *Syn*_BVMO whole-cell biotransformations in the flat panel photobioreactor ... 10
**Tab. S4**. Effect of gas composition on *Syn*_BVMO-specific activity ... 10
**Tab. S5**. Effect of gas composition and substrate addition on PSII photochemical performance ... 11
**Tab. S6**. Comparison of biotransformations employing concentrated and non-concentrated biomass for the oxidative biocatalysis of raspberry ketone ... 11
**Tab. S7**. Diagnostic NMR chemical shifts of salidroside and icariside D2 obtained by photosynthetic biotransformation ... 11
**Tab. S8**. Effect of biomass density on *Syn*_UGT catalytic performance ... 12
**Tab. S9**. List of oligonucleotides used in the study ... 12

### Supplementary methods

#### Construction of plasmids for transgenesis in *Nannochloropsis oceanica*

The expression plasmids for *Nannochloropsis oceanica* were generated using the plasmid pCpTE_YFP_TdT [16] as the starting backbone. First, the endogenous NdeI restriction site in the backbone was removed by site-directed mutagenesis PCR using the primers pCpTE-YFP_DelNdeI_FW and pCpTE-YFP_DelNdeI_RV (Table S9). Subsequently, a new NdeI restriction site was introduced upstream of the YFP coding sequence using the primers pCpTE-YFP_NdeI_FW and pCpTE-YFP_NdeI_RV (Table S9). The cTPLHCX1 signal peptide was synthesized as an oligonucleotide and cloned into the pCpTE_YFP_NdeI backbone using the KpnI and NdeI restriction sites, obtaining the plasmid pCpTE_cTPLHCX1.

For the construction of the cytosolic expression plasmid pCpTE_*Pp*BVMOY160H, the *Pp*BVMO_Y160H CDS was amplified from pET_*Pp*BVMOY160H [12] using the primers *Pp*BVMOY160H_NdeI_FW and *Pp*BVMOY160H_BstXI_RV (Tab. S9). The resulting PCR product and the modified pCpTE backbone, were digested with NdeI and BstXI (Thermo Fisher Scientific) and subsequently ligated. For construction of the thylakoid-targeted *Pp*BVMO_Y160H construct, the enzyme CDS was amplified using the primers *Pp*BVMOY160H_BstXI_FW and *Pp*BVMOY160H_BstXI_RV (Tab. S9), the pCpTE_cTPLHCX1 backbone and PCR product were digested with BstXI (Thermo Fisher Scientific), the resulting fragments were ligated to generate pCpTE_LHCX1_*Pp*BVMO in which the *Pp*BVMO_Y160H CDS is positioned downstream of the cTPLHCX1 signal peptide sequence. The same cloning strategy was used to generate the corresponding cytosolic and thylakoid-targeted *Cm*BVMO constructs. The *Cm*BVMO CDS was amplified from pET_*Cm*BVMO [12] using either *Cm*BVMO_NdeI_FW and *Cm*BVMO_BstXI_RV (Tab. S9) for cloning into the cytosolic expression backbone or *Cm*BVMO_BstXI_FW and *Cm*BVMO_BstXI_RV (Tab. S9) for cloning into the cTPLHCX1-containing backbone. The resulting PCR products were digested with the appropriate restriction enzymes and ligated into the corresponding backbones to generate pCpTE_*Cm*BVMO and pCpTE_LHCX1_*Cm*BVMO, respectively. All plasmid sequences were verified by whole-plasmid sequencing before transformation into *N. oceanica*.

### Supplementary results

#### Photosynthesis-driven oxyfunctionalization without external oxygen supply

To define gas-supply requirements for scale-up, we investigated whether photosynthetically evolved $O_2$ could sustain *Cm*BVMO activity without external $CO_2$ enrichment. This is relevant to processes coupling a $CO_2$-dependent photosynthetic host with an $O_2$-dependent biocatalytic reaction, where oxygen availability reflects the balance between photosynthetic production and cellular and catalytic consumption. Biotransformations of 5 mM raspberry ketone were performed under air or continuous flows of pure $N_2$ or $CO_2$ (50 reactor working volumes $min^{-1}$), following 20 min of gas equilibration. After 2 h, TyrAc production under $N_2$ and $CO_2$ reached approximately 73% and 54%, respectively, of that under bubbled air (Fig. S3), corresponding to specific activities of 4.50, 2.66 and 1.98 U $gDCW^{-1}$ under air, $N_2$ and $CO_2$, respectively (Table S4). Gas composition also affected cell physiology: after 1 h without substrate, Fv/Fm decreased from 0.281 under air to 0.24 under $N_2$ and 0.12 under $CO_2$ (Table S5). Under air, raspberry ketone addition further reduced Fv/Fm to 0.203, indicating altered regulation in the presence of the substrate.

The persistence of TyrAc production under $N_2$ is consistent with photosynthetically evolved $O_2$ supporting *Cm*BVMO activity. However, inorganic carbon depletion under $N_2$ may limit $CO_2$ fixation and promote alternative electron sinks, including Flv1/Flv3-mediated $O_2$ photoreduction [34], potentially competing with heterologous oxyfunctionalization for photosynthetic reducing equivalents and $O_2$.

To distinguish oxygen availability from carbon limitation, we tested an $O_2$-free atmosphere containing 1% $CO_2$ in $N_2$, providing inorganic carbon without externally supplied $O_2$ [35]. Under this condition, TyrAc production reached approximately 90% of the value under air, with no statistical difference between the two conditions ($p = 0.46$). Fv/Fm was also higher under $N_2$ supplemented with 1% $CO_2$ than under air during biotransformation (0.249 versus 0.203). These results indicate that photosynthetically generated $O_2$ was sufficient to sustain near-maximal BVMO activity when inorganic-carbon availability was maintained. Overall, these experiments identified air as a sufficient and operationally simple gas supply for subsequent process development, without a demonstrated enhanced productivity from the tested $CO_2$-supplemented atmosphere.

#### Balancing upstream oxyfunctionalization and downstream glycosylation in a photosynthetic co-culture

To establish an effective balance between oxyfunctionalization and glycosylation, *Syn*_BVMO and *Syn*_UGT were combined at a total $OD_{750}$ of 5, with *Syn*_UGT representing 50%, 75% or 90% of the population. Each co-culture was tested at light intensities of 100, 300 and 700 µmol photons $\bullet m^{-2} \bullet s^{-1}$ (Fig. S7). Salidroside was detected under all conditions, demonstrating the feasibility of distributing the multistep cascade across two photosynthetic strains.

Co-culture composition strongly affected substrate conversion and product distribution. Increasing the *Syn*_BVMO fraction accelerated raspberry ketone consumption and promoted TyrAc and tyrosol accumulation but did not consistently improve salidroside production. Conversely, co-cultures containing 90% *Syn*_UGT retained substantial raspberry ketone after 72 h, indicating insufficient upstream conversion despite their greater glycosylation capacity.

Light intensity further influenced cascade performance. At 100 µmol photons $\bullet m^{-2} \bullet s^{-1}$, limited oxyfunctionalization restricted tyrosol supply, thus salidroside accumulation remained limited. At 700 µmol photons $\bullet m^{-2} \bullet s^{-1}$, raspberry ketone consumption and tyrosol formation were enhanced, but salidroside accumulation remained low. Thus, enhanced upstream activity did not translate directly into increased final-product formation.

An intermediate light intensity of 300 µmol photons $\bullet m^{-2} \bullet s^{-1}$ provided the most effective balance, yielding approximately 0.24 mM salidroside in the 25:75 *Syn*_BVMO: *Syn*_UGT co-culture, compared with approximately 0.18 and 0.16 mM at *Syn*_UGT fractions of 50% and 90%, respectively.

Together, these results showed that optimizing strain proportions and illumination alone is insufficient to balance the distinct catalytic requirements of the cascade. This limitation motivated a sequential configuration, separating upstream oxyfunctionalization from downstream glycosylation into two separate reactions to enable independent optimization of each catalytic module.

### Supplementary figures

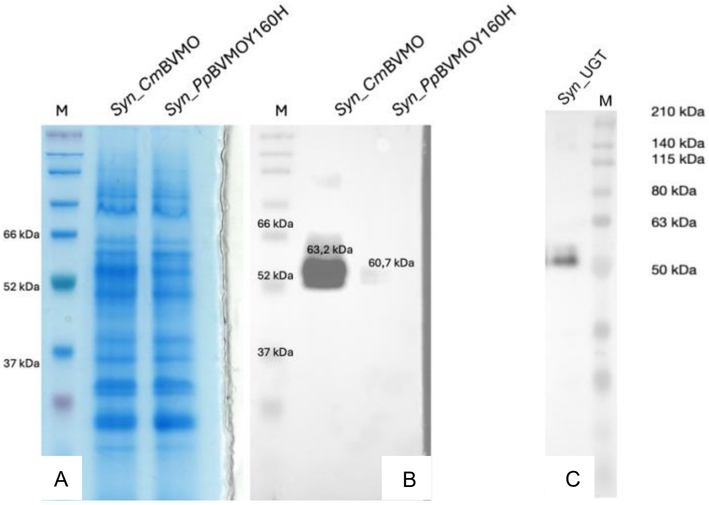


**Figure S1. Western-Blot analysis of protein extracts from transgenic Synechocystis strains**. **(A)**, UREA-Page, and **(B,C)** Western-Blot analysis of **(B)** *Syn_Cm*BVMO and *Syn_Pp*BVMOY160H protein extracts; **(C)**, Western-Blot analysis of *Syn*_UGT protein extract. Immunodetection was performed by an anti-His-Tag-HRP antibody (SB194b, Southern Blotting, Birmingham, USA). The indicated molecular weight of *Cm*BVMO (63,2 kDa), *Pp*BVMOY160H (60,7 kDa) and UGT85A1 (57.8 kDa) are calculated from the primary sequence of the His-tagged proteins. M, molecular marker.

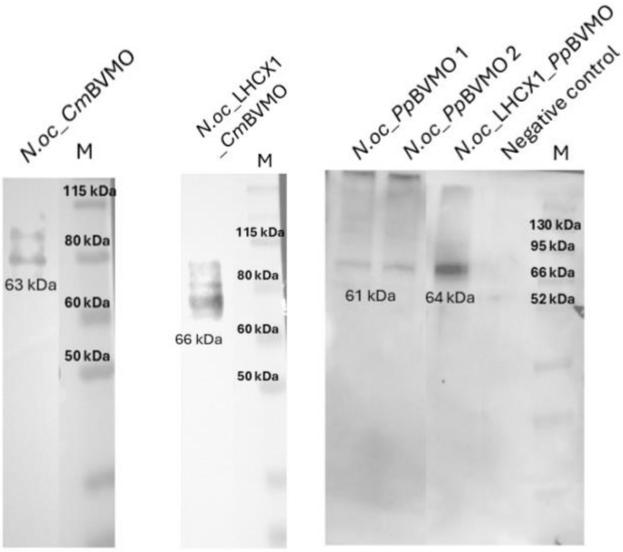


**Figure S2 Western-Blot analysis of protein extracts from transgenic *Nannochloropsis oceanica* strains**. Immunodetection was performed by an anti-His-Tag-HRP antibody (SB194b, Southern Blotting, Birmingham, USA). The indicated molecular weight of *Cm*BVMO (63,2kDa) and *Pp*BVMOY160H (60,7kDa) are calculated from the primary sequence of the His-tagged protein.

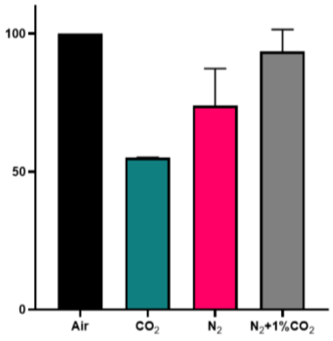


**Figure S3. Effect of gas composition on TyrAc production by *Syn*_BVMO.** Relative Tyrosol acetate yields after 2 h of biotransformation of 5 mM raspberry ketone at $OD_{750}$ = 5 under ambient air, 100% $CO_2$, 100% $N_2$ or 1% $CO_2$ in $N_2$. Yields are normalized to the air control (100%). Data are mean ± SD (n = 2 independent replicates).

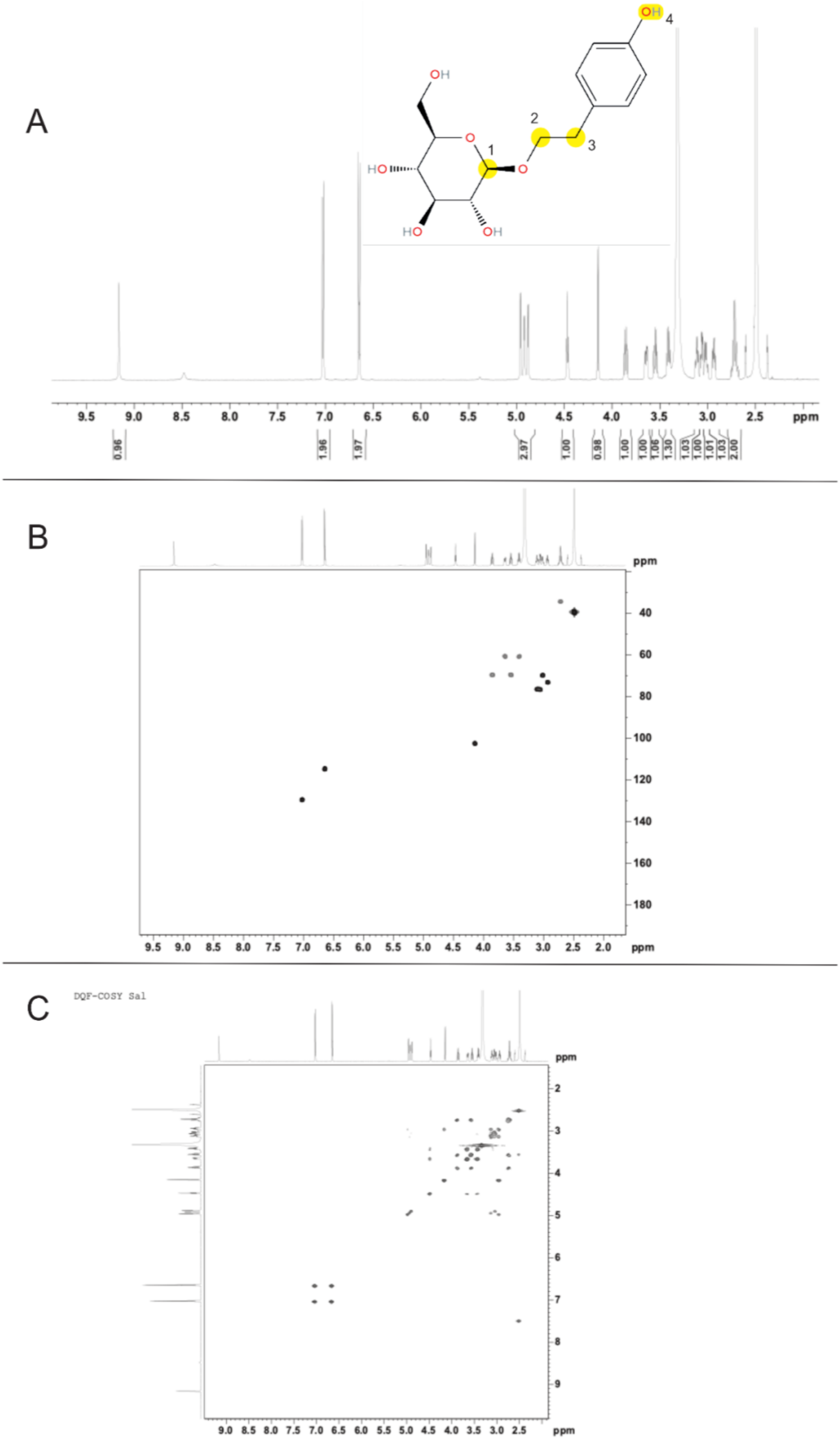

A
OH 4
OH
2
3
O
1
HO
O
HO
OH
9.5 9.0 8.5 8.0 7.5 7.0 6.5 6.0 5.5 5.0 4.5 4.0 3.5 3.0 2.5 ppm
0.96 1.96 1.97 2.97 1.00 0.98 1.00 1.00 1.06 1.30 1.03 1.00 1.01 1.03 2.00
B
ppm
40 60 80 100 120 140 160 180
9.5 9.0 8.5 8.0 7.5 7.0 6.5 6.0 5.5 5.0 4.5 4.0 3.5 3.0 2.5 2.0 ppm
C
DQF-COSY Sal
ppm
2 3 4 5 6 7 8 9
9.0 8.5 8.0 7.5 7.0 6.5 6.0 5.5 5.0 4.5 4.0 3.5 3.0 2.5 ppm

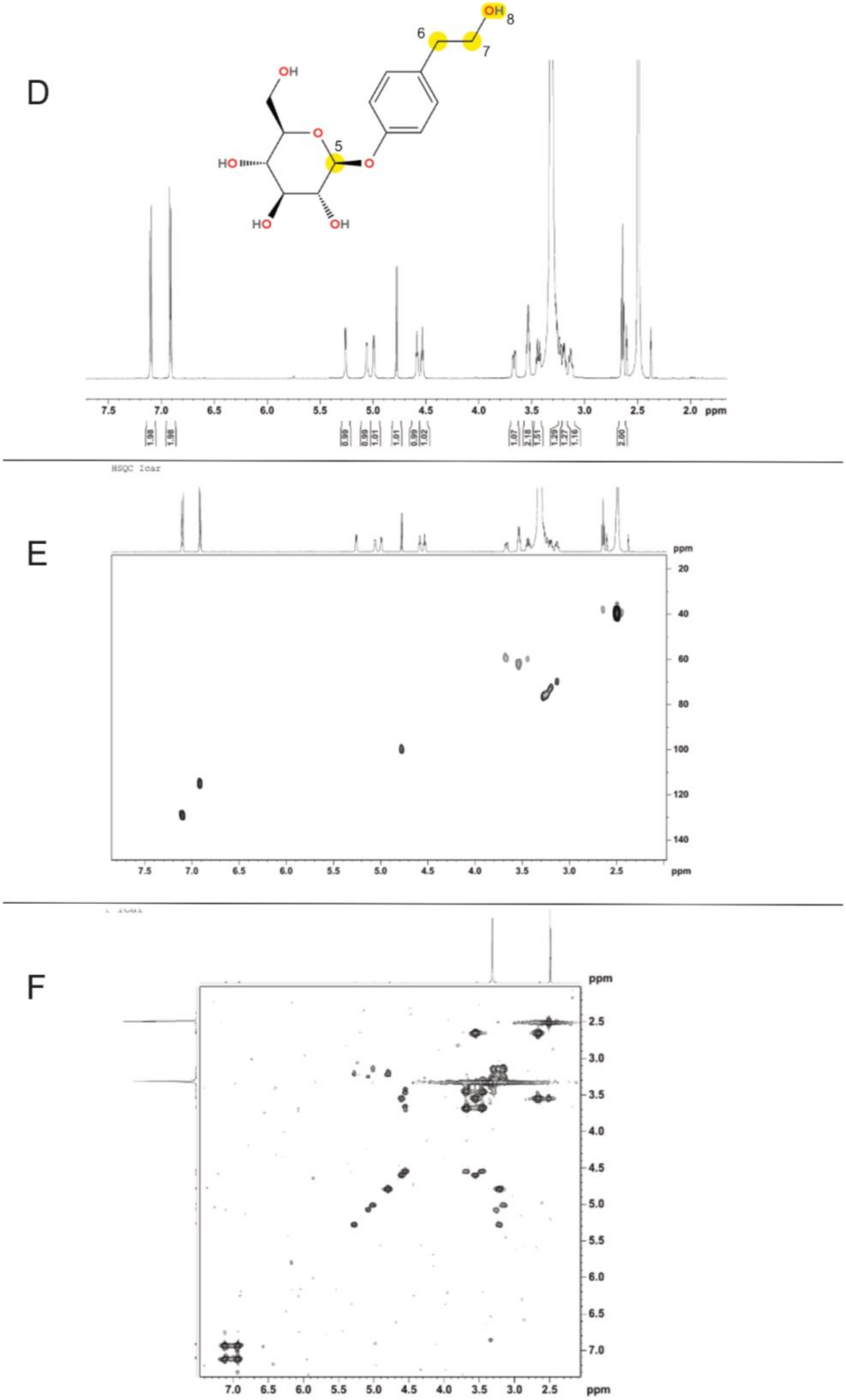


**Figure S4. NMR analysis of salidroside and icariside D2 produced by whole-cell biotransformation**.

**(A, D)** $^1H$ NMR spectra. **(B, E)** $^1H$–$^{13}C$ HSQC spectra. **(C, F)** DQF-COSY spectra. Both compounds were isolated from their respective reaction mixture by HPLC, lyophilised and dissolved in DMSO-$d_6$. Spectra were acquired as described in the Materials & Methods section.

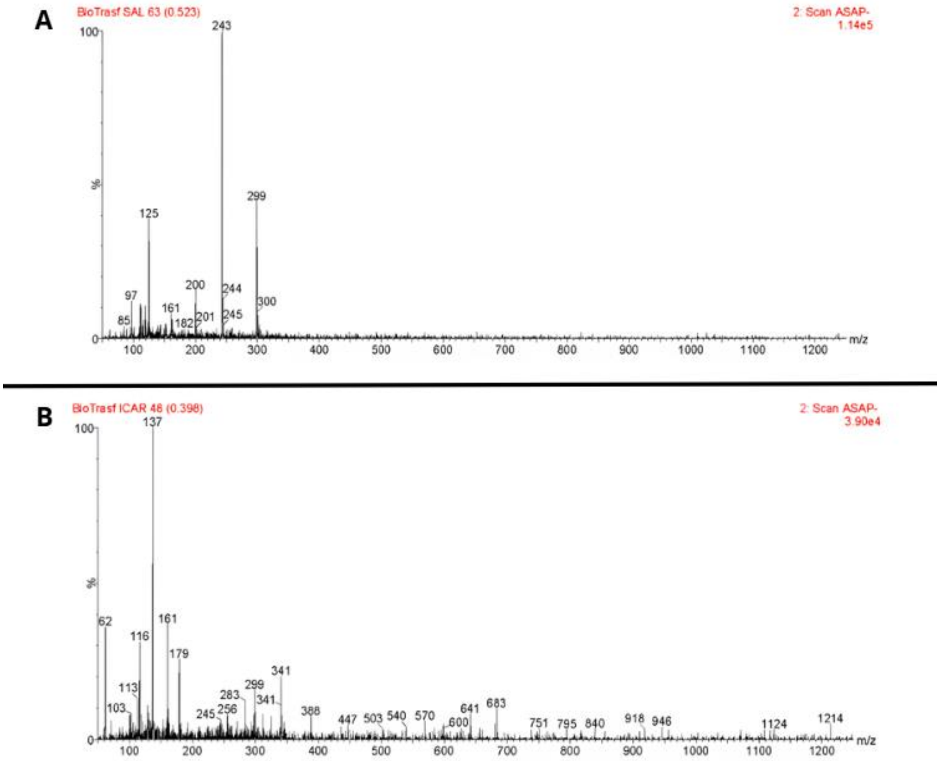


**Figure S5. MS analysis of biotransformations culture medium produced by *Syn*_UGT.** Direct insertion mass spectra ($ASAP^-$, negative ion mode) confirming product identity. **(A)** Biologically synthesized salidroside from *Syn*_UGT biotransformation, highlighting the diagnostic base peak at *m/z* 299 $[M-H]^-$, matching the fragmentation pattern of the commercial standard. **(B)** Mass spectrum of the biotransformation culture medium from *Syn*_BVMO, confirming the presence of icariside D2 (*m/z* 299, $[M-H]^-$) and its precursor 2-(4-$\beta$-D-glucopyranosyloxy-phenyl)-ethyl acetate (*m/z* 341, $[M-H]^-$).

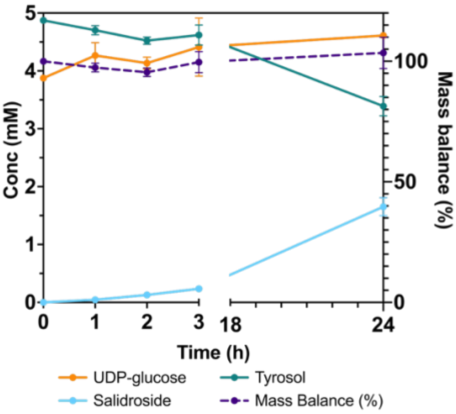


**Figure S6. *Syn*_UGT whole-cell biotransformation in the presence of UDP-glucose and tyrosol.** Concentration of UDP-glucose, tyrosol and salidroside formation in biotransformations at $OD_{750}$ = 5, 5 mM of substrates, calculated up to 24 hours. Data are mean ± SD (n = 3 independent replicates).

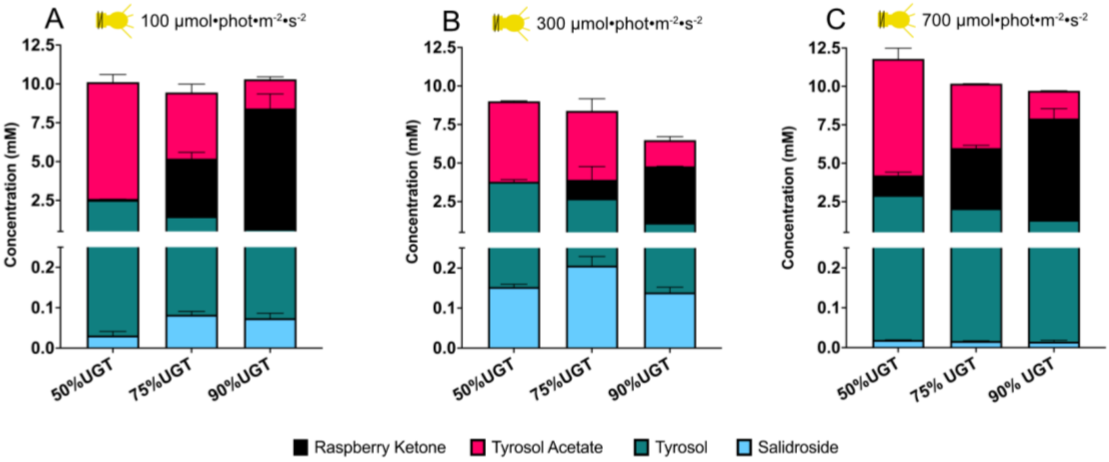


**Figure S7. Effect of co-culture composition and light intensity on salidroside production**. Product and substrate concentrations after 72 h at 100 **(A)**, 300 **(B)** and 700 **(C)** µmol photons •m−2 •$s^{-1}$ in co-cultures of *Syn*_BVMO and *Syn*_UGT at a total $OD_{750}$ of 5 and 10mM supplemented raspberry ketone, with *Syn*_UGT fractions of 50%, 75% or 90%. Data are mean ± SD (n = 2 independent replicates).

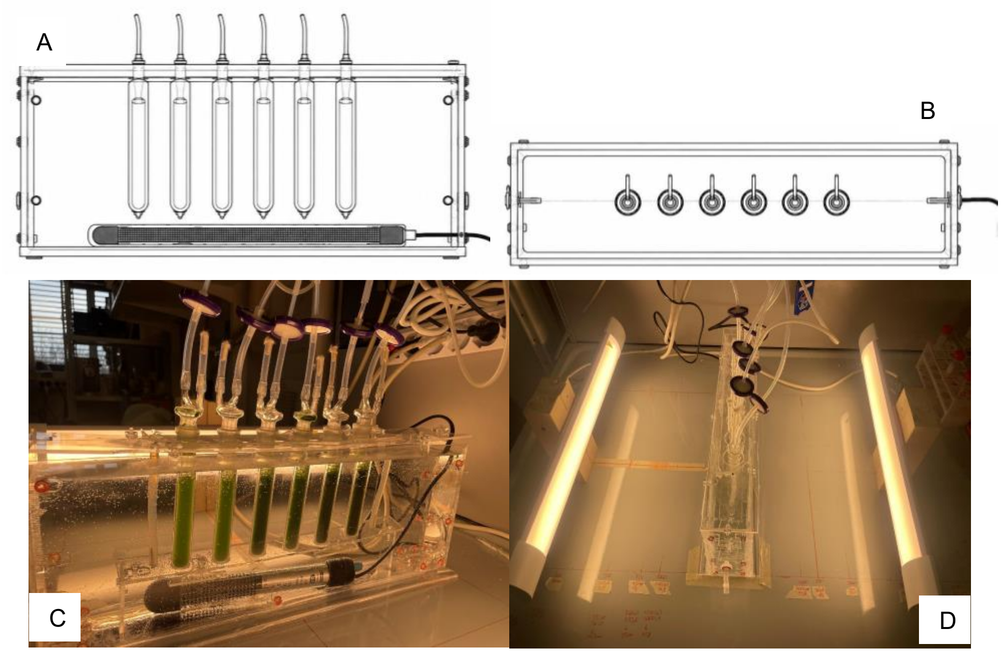


**Figure S8**. **Photobioreactor setup for small scale biotransformations**. **(A,C)** Lateral view of the plexiglass chamber; **(B,D)** top view showing the arrangement of the light system provided 2 lateral white LED light sources. Glass reactors are positioned within the temperature-controlled water bath and cultures are bubbled with independent gas inlet lines. The system allows simultaneous temperature control, bubbling and illumination of the six reactors.

### Supplementary tables

**Table S1. Effect of biomass concentration on specific activities and rates of products formation**. TyrAc and tyrosol production rates (mM/hour) and specific activity (Units/$g_{DCW}$) calculated in the first two hours since their appearance in the biotransformations of 10 mM raspberry ketone shown in Figure 3D-F, at optical densities at $OD_{750}$ of 5, 10 and 15. Data are mean ± SD (n = 2 independent replicates).

| **RATES** | $OD_{750}$**=5** | $OD_{750}$**=10** | $OD_{750}$**=15** |
| --- | --- | --- | --- |
| Tyrosol acetate | 0.48±0.02 | 0.91±0.03 | 1.25±0.05 |
| Tyrosol | 0.16±0.05 | 0.31±0.01 | 0.41±0.01 |
| **Specific activity (U•$g_{DCW}$)** | $OD_{750}$**=5** | $OD_{750}$**=10** | $OD_{750}$**=15** |
| Tyrosol acetate | 6.69±0.21 | 6.33±0.18 | 5.8±0.2 |
| Tyrosol | 2.20±0.76 | 2.16±0.09 | 1.88±0.02 |

**Table S2. TyrAc and tyrosol production in biotranformations by *Syn_*BVMO performed in vials and flasks**. TyrAc and tyrosol production rates ($mM•h^{-1}$) and specific activity (Units/gDCW) calculated in the first two hours. Maximum production in mM and time are reported on the left column. Data are mean ± SD (n = 3 independent replicates).

| | **Tyrosol acetate** | | **Tyrosol** | | **Maximum production** | |
| --- | --- | --- | --- | --- | --- | --- |
| | **Rate (mM/h)** | **Specific activity (U/$g_{DCW}$)** | **Rate (mM/h)** | **Specific activity (U/$g_{DCW}$)** | **Tyrosol acetate** | **Tyrosol** |
| **Vials** | 2.09±0.08 | 9.67±0.37 | 0.13±0.01 | 0.62±0.04 | 7.24 ± 0.18 mM (6h) | 2.58 ± 0.10 (48h) |
| **Flasks** | 1.09±0.08 | 5.04±0.35 | 0.08±0.01 | 0.36±0.05 | 5.43±0.75 mM (6h | 2.67±0.46 (48h) |

**Table S3. Production rates and specific activities of *Syn_*BVMO whole-cell biotransformations in the flat panel photobioreactor.** TyrAc and tyrosol production rates (mM/hour) and specific activity (Units/$g_{DCW}$) calculated over the first 2 h after the first detection of each compound. Maximum concentrations (mM) of TyrAc and tyrosol are reported with the time at which they were reached in the right column. Data are mean ± SD (n = 3 independent replicates).

| **Tyrosol acetate** | | **Tyrosol** | | **Maximum production** | |
| --- | --- | --- | --- | --- | --- |
| **Rate (mM/h)** | **Specific activity (U/$g_{DCW}$)** | **Rate (mM/h)** | **Specific activity (U/$g_{DCW}$)** | **Tyrosol Acetate** | **Tyrosol** |
| 0.50±0.12 | 6.99±1.17 | 0.11±0.07 | 0.91±0.21 | 4.37±0.29 mM (8h) | 2.66±0.46 (48h) |

**Table S4. Effect of gas composition on *Syn*_BVMO-specific activity.** Specific activity for TyrAc formation during the first 2 h of biotransformation of 5 mM raspberry ketone at $OD_{750}$ = 5 under air, $N_2$ or $CO_2$. Data are mean ± SD (n = 2 independent replicates).

| **Specific activity (U•$g_{DCW}$)** | **AIR** | $N_2$ | $CO_2$ |
| --- | --- | --- | --- |
| Tyrosol acetate | 4.50±0.13 | 2.66±0.48 | 1.984±0.004 |

**Table S5**. **Effect of gas composition and substrate addition on PSII photochemical performance.** Maximum quantum yield of photosystem II (Fv/Fm) in *Syn*_BVMO cells at $OD_{750} = 5$, measured after 2 h under the indicated gas compositions, with or without 5 mM raspberry ketone. Data are mean ± SD (n = 2 independent replicates).

| Substrate | Gas composition | Fv/Fm |
| --- | --- | --- |
| - | Air | 0.28±0.01 |
| - | 100% $CO_2$ | 0.12±0.01 |
| - | 100% $N_2$ | 0.24±0.01 |
| Yes | Air | 0.20±0.01 |
| Yes | 1% $CO_2$ in $N_2$ | 0.25±0.01 |

**Table S6. Comparison of biotransformations employing concentrated and non-concentrated biomass for the oxidative biocatalysis of raspberry ketone.** Specific activities are reported after 2 h of reaction under the different experimental conditions ($OD_{750}$ = 3, 4, and 5 for non-concentrated biomass; $OD_{750}$ = 5 for concentrated biomass). E-factors are reported after 2 and 24 h of reaction; E-factor$^+$ also accounts for energy consumption expressed as an equivalent amount of $CO_2$. For the 24 h calculations, product yields were assumed to be identical for concentrated and non-concentrated biomass.

| Experimental condition | | Time | Specific activity ($U \bullet g_{DCW}^{-1}$) | | E-factor | E-factor+ |
| --- | --- | --- | --- | --- | --- | --- |
| | | | **Tyrosol acetate** | **Tyrosol** | | |
| Concentrated biomass ($OD_{750}$ = 5) | | 2 h | 6.08±0.37 | 1.22±0.06 | $(3.45±0.19) \times 10^4$ | — |
| Non-concentrated biomass | $OD_{750}$ = 3 | 2 h | 7.85±0.38 | 1.38±0.07 | $(9.34±0.76) \times 10^3$ | — |
| | $OD_{750}$ = 4 | | 5.71±0.27 | 0.98±0.03 | $(6.94±0.26) \times 10^3$ | — |
| | $OD_{750}$ = 5 | | 5.44±0.64 | 1.51±0.02 | $(5.95±0.59) \times 10^3$ | — |
| Concentrated biomass ($OD_{750}$ = 5) | | 24 h | — | — | $(3.16±0.12) \times 10^3$ | $(1.90±0.20) \times 10^6$ |
| Non-concentrated biomass ($OD_{750}$ = 5) | | 24 h | — | — | $(5.27±0.20) \times 10^2$ | $(3.80±0.14) \times 10^5$ |

**Table S7**. **Diagnostic NMR chemical shifts of salidroside and icariside D2 obtained by photosynthetic biotransformation.** $^1H$ and $^{13}C$ chemical shifts (δ, ppm) were determined from $^1H$ NMR and $^1H$–$^{13}C$ HSQC spectra acquired in DMSO-$d_6$, with signal assignments supported by DQF-COSY experiments. The selected signals highlight differences in the anomeric proton, side-chain methylene groups and free hydroxyl group, consistent with the distinct glycosylation positions of the two regioisomers. In brackets are inserted the referring $^1H$ and $^{13}C$ as numbered in Fig. S4.

| NMR assignment | Salidroside δH (ppm) | Salidroside δC (ppm) | Icariside D2 δH (ppm) | Icariside D2 δC (ppm) |
| --- | --- | --- | --- | --- |
| Anomeric | 4.15 (doublet-**H1**) | 103 (**C1**) | 4.78 (doublet-**H5**) | 100 (**C5**) |
| Benzylic $CH_2$ (Ar–$CH_2$–) | 2.7 (quartet-**H3**) | 30 (**C3**) | 2.655 (triplet-**H6**) | 37 (**C6**) |
| Terminal $CH_2$ (–$CH_2$–O–R) | 3.85 (quartet-**H2**) | 70 (**C2**) | 3.55 (triplet of doublets-**H7**) | 62 (**C7**) |
| Free OH (phenolic/aliphatic) | 9.18 (singlet-**H4**) | — | 4.58 (triplet-**H8**) | — |

**Table S8. Effect of biomass density on *Syn*_UGT catalytic performance.** Volumetric production rates ($mM \bullet h^{-1}$) and biomass-specific activities ($U \bullet g_{DCW}^{-1}$) for salidroside formation during biotransformation of 5 mM tyrosol at $OD_{750}$ values of 5, 10 and 15. Rates were calculated over the first 2 h after salidroside was first detected. Data are mean ± SD (n = 3 independent replicates).

| **Rate** | **$OD_{750}$=5** | **$OD_{750}$=10** | **$OD_{750}$=15** |
| --- | --- | --- | --- |
| Salidroside | 0.055±0.008 | 0.09±0.01 | 0.146±0.006 |
| **Specific activity ($U \bullet g_{DCW}^{-1}$)** | **$OD_{750}$=5** | **$OD_{750}$=10** | **$OD_{750}$=15** |
| Salidroside | 0.69±0.12 | 0.64±0.06 | 0.68±0.03 |

**Table S9. List of oligonucleotides used in the study.**

| **Primer name** | **Sequence (5’-3’)** |
| --- | --- |
| pCpTE-YFP_DelNdeI_FW | acaccgcatattgtgcactctc |
| pCpTE-YFP_DelNdeI_RV | gagagtgcacaatatgcggtgt |
| pCpTE-YFP_NdeI_FW | atatatcatatggtgagcaagggcgagg |
| pCpTE-YFP_NdeI_RV | tataatacatatgctcggaggggaggatga |
| *Cm*BVMO_BstXI_FW | atccattagcgtggatgggagcggagctcaaccaat |
| *Cm*BVMO_BstXI_RV | taccacgctaatggcgctacagcgaagccttcgtac |
| *Cm*BVMO_NdeI_FW | atgcatacatatgggagcggagctcaaccaat |
| *Pp*BVMOY160H_BstXI_FW | atccattagcgtggatggctgagttcgatgctgttata |
| *Pp*BVMOY160H_BstXI_RV | taccacgctaatggctcgagtgcggccgccagc |
| *Pp*BVMOY160H_NdeI_FW | atgcatacatatggctgagttcgatgctgttata |
